# Adding new transcripts and fusion junctions to reference annotations from nanopore direct RNA reads with Autoref

**DOI:** 10.64898/2026.12.06.771656

**Authors:** Nikolay E. Shirokikh, Pratosh Sathishkumar, Bac Dao, Shafi Mahmud, Faiza Chowdhury, Agin Ravindran, Danielle Rudler, Robert J. Weatheritt, Alice Cleynen

**Affiliations:** Australian Centre for RNA Therapeutics in Cancer (ACRTC), School of Human Sciences, The University of Western Australia, Perth, WA 6009, Australia; EMBL Australia Partner Laboratory at the Australian National University, the Centre for Computational Biomedical Sciences and the Shine-Dalgarno Centre for RNA Innovation, The John Curtin School of Medical Research, The Australian National University, Canberra, ACT 2601, Australia; Garvan Institute of Medical Research, EMBL Australia, Sydney, NSW, Australia; School of Biotechnology and Biomolecular Sciences, University of New South Wales, Sydney, NSW, Australia; Laboratoire Jean Kuntzmann, Université Grenoble Alpes, CNRS, Bâtiment IMAG, 150 Place du Torrent, 38400 Saint-Martin-d’Hères, France

**Keywords:** nanopore direct RNA sequencing, transcript discovery, reference annotation, long-read transcriptomics, transcript assembly, gene fusion, blind benchmark, reproducible software

## Abstract

Nanopore direct RNA sequencing can read the full-length native transcripts, yet an analysis sees only those in its reference annotation. Autoref assembles unannotated transcripts from a spliced genome alignment of the reads, selects or discards each by explicit rules and appends them to the reference annotation, which a quantifier, such as INDEGRA in our pipeline, can then read. Autoref refuses models whose intron chain is that of a known transcript or a contiguous part of one, and reports fusion and back-splice junctions within single reads as junction calls. In a blind synthetic benchmark, Autoref’s operating point had an F1 of 0.513, against at most 0.345 for four major assemblers. In post hoc analyses, Autoref still led without models re-stating the annotation (0.511 against at most 0.460) and with one call counted per recovered transcript (0.364 against 0.311); with both together, StringTie2 led, 0.434 against 0.363. Autoref also led on mouse and *Arabidopsis* collections, species it was not tuned on, with the same exception. At gene level, the junction calls recovered 67 to 81 of the 100 partnered fusions in each of three fusion classes, against 28 to 33 for one run of an aberrant-transcript caller. Of 200 transcripts withheld from the annotation of four HEK293T samples, Autoref with its filter off recovered 125 to 146 per sample, against StringTie2’s 142 to 146. On public spike-ins, where its precision was the lowest of the tools that made models, its F1 trailed the best tool’s, 0.163 to 0.329 against 0.744 to 0.842. Autoref serves direct RNA sequencing studies that want an extended reference tailored to their system, with every call traceable to its rule: deep sequencing of any reference target, less well annotated genomes, and rearranged transcriptomes such as those of cancer. Autoref 1.9.4 executables for Linux, macOS and Windows (source not released): https://github.com/Arnaroo/Autoref. The benchmark’s generator, scorer and run scripts with the tuning collections, open code: `benchmark/` in the same repository.

## 1 Introduction

A reference annotation bounds what a transcriptome experiment can see. Even the arguably most developed human annotation remains substantively incomplete for transcript isoforms and for noncoding genes (Amaral et al. 2023). A sample can contain transcripts that no annotation lists: isoforms with new splice sites or retained introns, fusions between genes and circular RNAs, several of them drivers or markers of disease (Mertens et al. 2015, Kristensen et al. 2019, Cmero et al. 2021). Long reads are increasingly available and can show such transcripts in their full length. Indeed, the Long-read RNA-Seq Genome Annotation Assessment Project (LRGASP) found unannotated transcripts even in well-annotated genomes (Pardo-Palacios et al. 2024). Nanopore direct RNA sequencing (DRS) reads the native molecule, without reverse transcription or amplification (Garalde et al. 2018). It is the closest available analytical point to the native RNA state, where one read can carry a full transcript’s exon chain with its poly(A) tail and nucleotide modifications, as they occur natively (Workman et al. 2019).

A read quantifier can assign a read only to a transcript in its reference. The reads of a missing transcript are left unplaced or credited to an annotated relative: the missing transcript goes unseen, and the abundances of its relatives are distorted. A typical DRS read targets a 3′-polyadenylated RNA, starts at the poly(A) tail and stops where its molecule was broken or the reading ended, so many reads fall short of the 5′ end (Workman et al. 2019). A fragment of an annotated transcript can then pass for a transcript with a new start, and long-read tools differ in how they handle such degradation (Pardo-Palacios et al. 2024). A method that discovers transcripts from DRS must therefore treat the integrity of what it reads as evidence: reads that cover only part of a known transcript, while numerous, are not a discovery.

Reference-guided assemblers build transcript models from long reads, with the annotation as a guide (Table 1). StringTie2 (Kovaka et al. 2019), FLAIR (Tang et al. 2020, Tang et al. 2024), IsoQuant (Prjibelski et al. 2023) and Bambu (Chen et al. 2023) keep a candidate by its read support, by its coverage in a graph of splice junctions, or by a classifier trained on the sample.

**Table 1.** Comparison of the tools available for various types of transcript discovery.

| **Tool** | **Reads** | **Keeps a model by** | **Writes** | **Same output on a re-run** |
|---|---|---|---|---|
| Autoref 1.9.0 (1.9.3 on H1975) | the genome alignment of every read; INDEGRA’s allocation; the annotation and the genome | a set of rules: the precision filter, on geometry against the annotation, whose passing calls are the operating point, and a set minimum of 2 supporting reads; a score ranks only; no fitted model | the annotation with its discoveries appended; a table of calls, each with its rule’s verdict: NIC, NNC, genic, antisense, fusion, intergenic, read-through; junction calls: fusion candidates, inversions, back-splices | identical across --threads (measured at 1, 2, 4 and 8) and across runs; the full discovery set’s re-alignment above one thread not guaranteed, no divergence seen |
| StringTie2 2.2.3 | the genome alignment of every read; the annotation as a guide; long-read mode | flow through a splice graph pruned of weakly supported edges; splice sites corrected within 10 bp | assembled transcripts; the new ones novel isoforms or transcripts at unannotated loci | the same models, coverage and expression, under other identifiers and in another order |
| FLAIR 2.0.0 | the genome alignment as BED, the reads, the annotation and the genome; support 1 (default 3), every model kept | reads corrected to annotated splice sites within 10 bp and grouped by splice-junction chain; a minimum of supporting reads | collapsed isoforms; the new ones novel isoforms or transcripts at unannotated loci | identical |
| IsoQuant 3.6.2 | the genome alignment, the annotation and the genome; nanopore mode | full-length paths through an intron graph; a novel model needs five full-splice-match reads and 2% of the graph’s maximum coverage | transcript models; the new ones novel isoforms or transcripts at unannotated loci | identical, its run-time header aside |
| Bambu 3.12.1 | the genome alignment, the annotation and the genome; discovery on | a classifier trained on the sample’s annotated read classes (a pre-trained one below 1,000 expressed annotated transcripts); kept up to a novel discovery rate recommended from the data (0.238 on the rehearsal collection) | an extended annotation; the new ones novel isoforms or transcripts at unannotated loci | identical |
| LINDTIE 0.2.2 | the raw reads: the case within the whole real run against a control (design B), or the case alone (single-sample, with a cancer-gene filter) | differential expression against the controls with edgeR (Robinson et al. 2010), then rules | a ranked table of variants per case: fusions, insertions, deletions, novel and extended exons, retained introns, novel junctions | no (RNA-Bloom2): each number one draw |

BED, browser extensible data; NIC and NNC, the SQANTI categories novel in catalog and novel not in catalog; SQANTI, a tool that classifies transcript models by their structure against an annotation.

In LRGASP such tools performed best in well-annotated genomes, yet accurate prediction of novel transcripts was challenging for all of them (Pardo-Palacios et al. 2024). Their models are collinear exon chains on one strand of one chromosome, so they cannot express a fusion between chromosomes or a back-splice, the end of an exon joined to the start of an earlier one. Callers of aberrant transcripts take the complementary view. MINTIE assembles each case de novo and reports the transcripts it expresses beyond its controls, as fusions, structural variants and novel splice variants (Cmero et al. 2021); LINDTIE carries this design to long reads (https://github.com/DavidsonGroup/LINDTIE), and long-read fusion callers such as JAFFAL report gene fusions (Davidson et al. 2022). Their product is, in contrast, a list of variants, and not a reference that a quantifier can read.

Here we describe Autoref, a tool that adds to a reference annotation transcripts revealed by DRS reads (Fig. 1). Three design choices set it apart. First, it treats integrity as evidence. From the spliced genome alignment of every read (the same alignment that the assemblers read), it assembles a model for each intron chain evidenced by two or more reads. Autoref refuses a model whose intron chain is that of a known transcript or a contiguous part of one.

**Figure 1.**
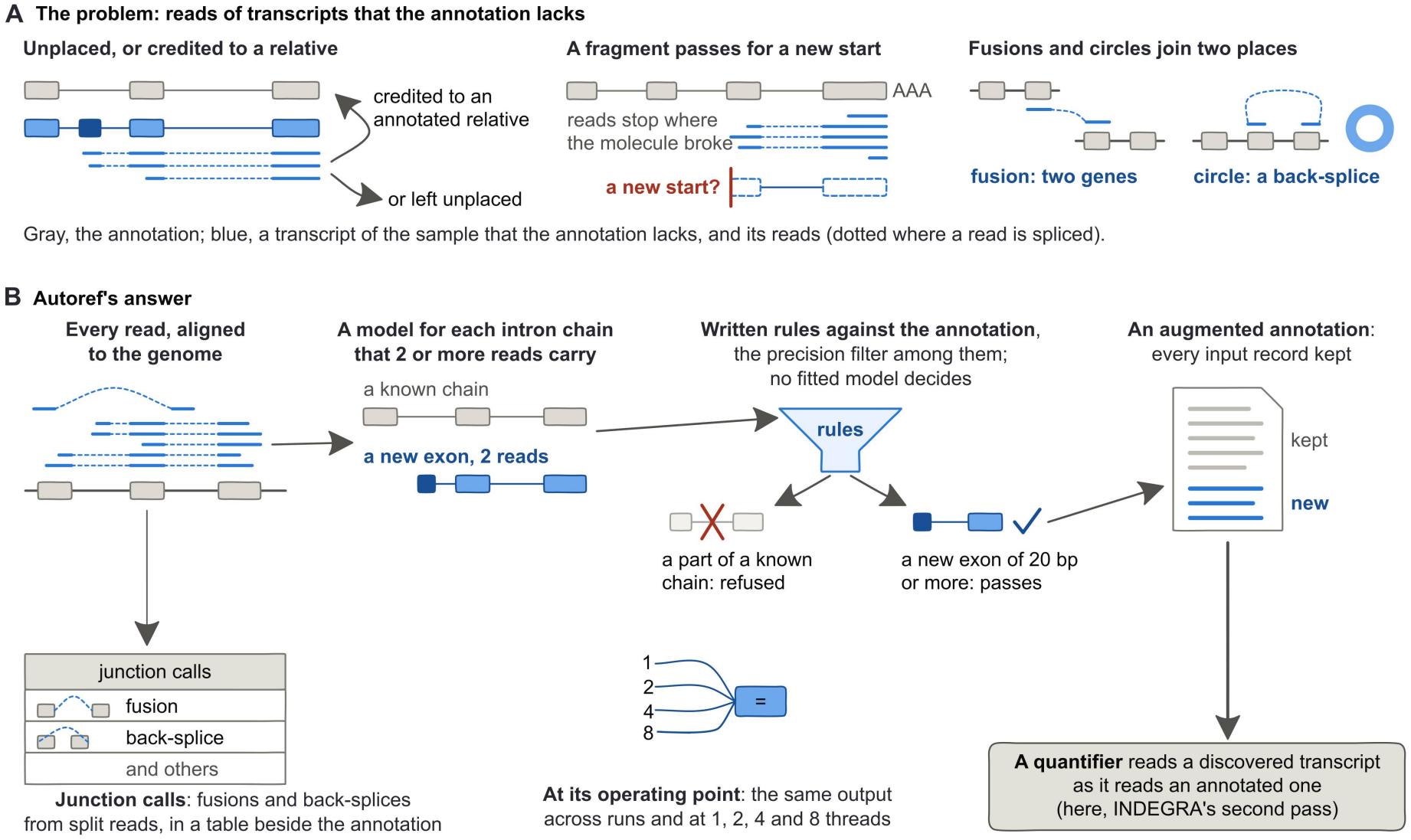
Autoref adds to the annotation the transcripts discovered in a sample’s direct RNA reads. **(A)** The problem. A read quantifier can assign a read only to a transcript in its reference. The reads of a missing transcript (blue) are left unplaced or credited to an annotated relative (gray). A direct RNA read starts at the poly(A) tail and stops where its molecule was broken or the reading ended. A fragment of an annotated transcript can then pass for a transcript with a new start. The reads of a fusion join two genes. The reads of a circular RNA join the end of an exon to the start of an earlier one, a back-splice. **(B)** Autoref’s answer. Autoref reads a spliced genome alignment of the reads, the annotation and the genome. Release 1.9.0 also reads the allocation made by the first pass of the quantifier INDEGRA. Autoref builds a model for each intron chain that 2 or more reads carry. Written rules judge every call against the annotation. No fitted model takes part in a decision. A model whose intron chain is an annotated chain, or a contiguous part of one, is refused. The precision filter passes a call that varies an annotated transcript only when it adds or removes at least 20 bp of exon. Autoref appends its new models to the annotation and keeps every annotated transcript, providing an augmented, data-driven annotation. A quantifier can then read a discovered transcript as it reads an annotated one. In our pipeline, that quantifier is INDEGRA’s second pass. Autoref reports junctions between two parts of one read as junction calls, in a table beside the annotation. Junction calls carry fusions and back-splices. Autoref’s operating point is the set of calls that pass the precision filter. Autoref is deterministic: its operating point’s output is the same across runs and at 1, 2, 4 and 8 threads.

At the operating point this judgement rests only on how the reads align against the annotation. INDEGRA’s estimates of fragmentation score only the calls of a second path (Methods 2.2). Second, its choices are explicit: a set of rules, specific to each suspected case, judges every call against the annotation. No fitted model is employed, and every call inherits and records the verdict of the rule that kept or refused it. Third, it extends the reference. Autoref appends its models to the input annotation and keeps every original annotated record. Beside the annotation, Autoref reports junctions between two parts of one read as junction calls, which carry fusions and back-splices. While Autoref can be part of any pipeline, in the processing example we set here it reads the first pass of our quantifier INDEGRA, which allocates reads by each transcript’s fragmentation profile (Cleynen et al. 2024). In this case, INDEGRA’s second pass quantifies the extended annotation.

Because the authors of a method choose how it is tested and tend to find it the best (Norel et al. 2011), we kept the data on which Autoref was developed apart from the data on which it was tested. Its rules were tuned on synthetic collections, sets of simulated reads from transcripts that we planted so that the right answer is known. The benchmark was fixed before anything was measured on a new, held-out collection, scored blind only once. Every result we report on it comes from that scoring, and the few later analyses are marked post hoc. We also tested Autoref on real reads where the truth is a set of transcripts kept out of the reference: annotated transcripts that we removed from it, and spike-in isoforms that it lacks. Finally, so that Autoref’s own tuning did not favour it, we tuned each assembler on the same two collections as Autoref, with 21 to 25 configurations each against Autoref’s 30 (Weber et al. 2019), and compared them on two new collections built on mouse and *Arabidopsis* backgrounds.

## 2 Methods

### 2.1 Overview of Autoref

Autoref writes the transcripts a sample expresses that are absent in the reference annotation into an enhanced annotation (GFF3), which a quantifier reads as it reads the original (Fig. 1B). Autoref reads a spliced genome alignment of the reads, the annotation and the genome. It also reads the read allocation and the per-transcript integrity table made by the first pass of the quantifier INDEGRA (Cleynen et al. 2024); a run starts only when both tables are given, although at the operating point every call is made from the genome alignment (Section 2.2). In our pipeline, INDEGRA’s second pass quantifies the enhanced annotation. Beside the annotation, Autoref writes a discovery table, with one row per *call* (one output record, whose *model* is its exon chain), and a table of *junction calls*. Every Autoref number here comes from release 1.9.0 unless another release is named.

### 2.2 How Autoref builds a model and keeps or refuses it

Autoref builds its models from the spliced genome alignment. It first moves each read’s splice sites that lie within 2 bp of an annotated site onto that site. It then sorts the reads of each locus and strand by their intron chain, taking intron ends within 5 bp of each other as one, and builds one model for every chain that 2 or more reads carry. A model whose chain is an annotated chain, or a contiguous part of one, is a known transcript or a fragment of one, and it is refused. The exception is a fragment whose end exon runs on through introns that its reads span. Every other model is named by its relation to the annotation, in the categories of SQANTI (Tardaguila et al. 2018) or as a read-through (Table 1); Appendix A gives every rule and its parameters.

A second path builds models on INDEGRA’s allocation of reads to annotated transcripts. Such a model follows the intron chain of the transcript its reads were allocated to, or a contiguous part of it, so the chain test refuses it as known, and this path can add only new ends and small features. On the tuning collections, the few calls from that path were single exons, all refused by the precision filter, so every call of the operating point came from the genome alignment. INDEGRA’s estimates of fragmentation and integrity score only that path’s calls, so on these collections they played no part in any call of the operating point.

### 2.3 The precision filter, the score and the junction calls

The precision filter sets Autoref’s *operating point*. It compares each call with its closest annotated transcript, the one sharing most exonic bases with it, and writes its verdict beside the call: “pass”, or the reason for refusal. A call that varies an annotated transcript passes only when it adds or removes at least 20 bp of exon against it, so a smaller difference is refused even when it is real. Such a call that shares no exonic base with any annotated transcript on its strand has nothing to be compared with, and it is refused as well. The filter also refuses three other kinds of call:

1. a call that becomes an annotated chain, whole or in part, once its unannotated splice sites within 10 bp of an annotated site are moved onto it;
2. a single-exon antisense call;
3. a single-exon genic, fusion or read-through call that lies inside one annotated exon, or that covers an annotated intron that none of its reads spans.

A score then ranks the calls. Junctions between two parts of one read are reported as junction calls when at least 2 distinct reads state them within 10 bp (Table 1); junction calls do not alter model, score or verdict.

We scored four outputs of the same Autoref binary (Appendix B). The *operating point* is Autoref’s selective setting: the calls that pass the filter. The *unfiltered set* is the same analysis with the filter off, every call kept with its verdict. The *full discovery set* also has the filter off and adds a permissive re-alignment of every read (Li 2018) with the detectors of circles, chimeras and pre-mRNA, but drops intergenic models under 200 nt. The *junction calls* are the operating point’s split-read records.

### 2.4 Synthetic collections and their ground truth

One seeded generator (Data availability) plants transcripts on GRCh38 with Ensembl’s annotation (Dyer et al. 2025), draws reads anchored at their 3′ ends, as direct RNA reads are, and adds nanopore errors with Badread (Wick 2019) (Appendix C). It plants up to 37 classes (Fig. 2; Table A1). The *real* classes are those a tool should report: nine of Autoref’s own and MINTIE’s fifteen simulated variant classes (Cmero et al. 2021), each variant planted beside its unmodified base transcript, a *wild-type twin*. Thirteen classes are *decoys*, molecules no tool should report; five of them are *near-miss decoys*, a few bases from a variant. Three collections mix their synthetic reads into one real HEK293 direct RNA run, the *background run* (Table 2). Autoref 1.8 and 1.9 were tuned on two of them, the *tuning collections*: the *earlier tuning collection*, of 17 classes, and the *rehearsal collection*, with all 37. The third, the *held-out collection*, has 4,879 planted transcripts, 4,852 of them (99.4%) with a read. All tools were blinded to the planted truth, and none was tuned on the held-out collection. The genome alignment that Autoref and every assembler read holds synthetic reads alone, so that every call from it can be checked against the truth; the background run enters only INDEGRA’s allocation, which Autoref’s second path reads, and LINDTIE.

**Figure 2.**
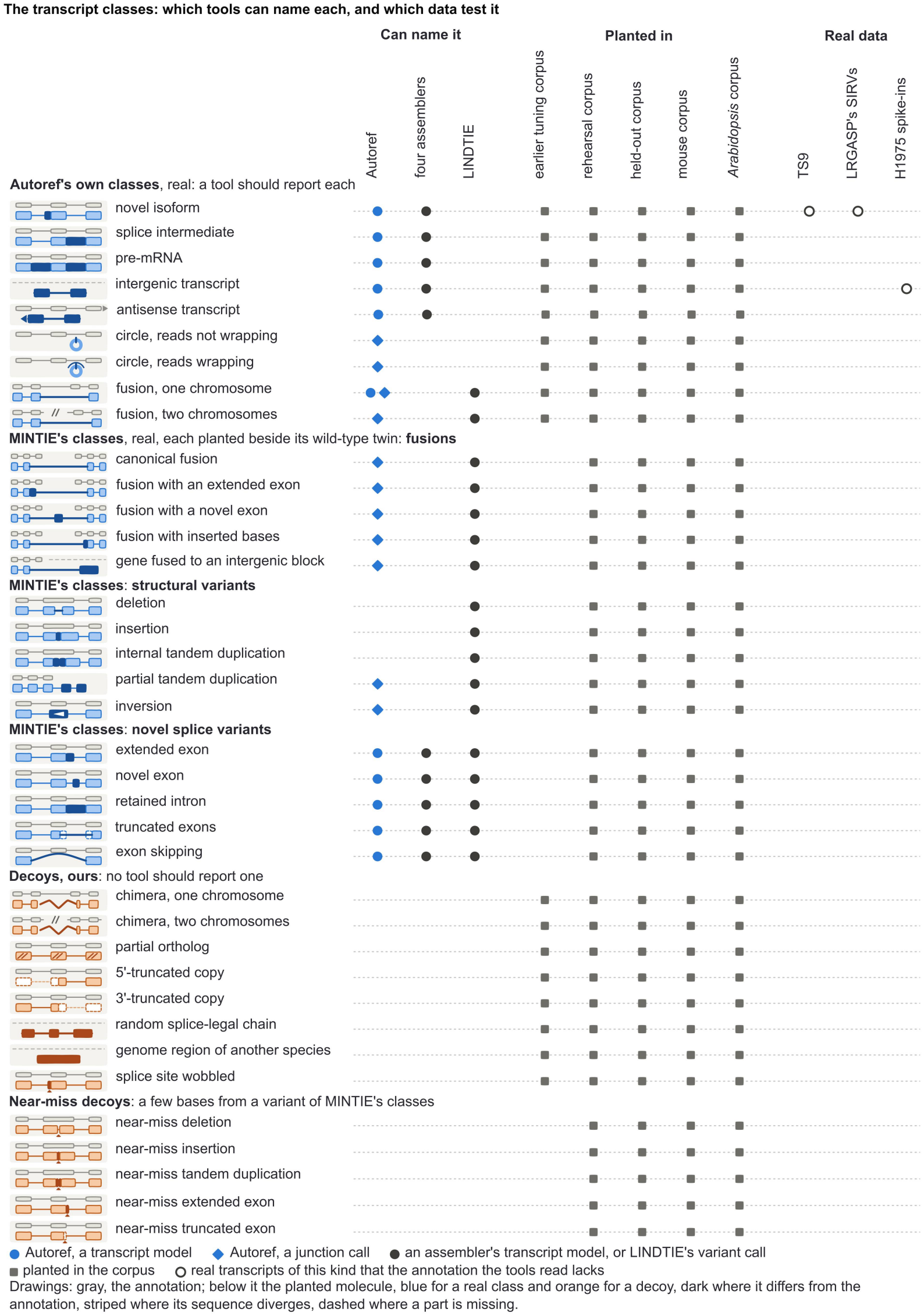
The planted transcript classes and their detectability across the tools. Each row is one of the 37 classes that the synthetic collections plant (Table A1). A ring is a circular RNA, a zigzag a join at a non-canonical breakpoint, and two slashes another chromosome. **Can name it**: whether a tool’s output can state the variant itself, as listed in Table 1. Autoref writes transcript models (dot) and junction calls (diamond). The four assemblers, StringTie2, FLAIR, IsoQuant and Bambu, write transcript models, which cannot express a fusion between chromosomes or a back-splice. LINDTIE writes variant calls. The marks depict the output of each tool. Figure 4 additionally scores the tools on classes they cannot formally name, by counting a call that overlaps the planted gene under the gene-level rule (Methods). **Planted in**: the two tuning collections (the earlier tuning collection, which plants Autoref’s classes and Autoref’s decoys, and the rehearsal collection), the held-out collection of the blind benchmark, and the mouse and *Arabidopsis* collections. **Real data**: real transcripts of a kind that the annotation lacks. In TS9, these are the 200 most expressed annotated transcripts, withheld from the annotation. In LRGASP’s data, they are the SIRV isoforms that Lexogen’s incomplete annotation lacks. In H1975, they are the sequin and SIRV spike-ins.

**Table 2.** The datasets used and the definition of ground truths within them.

| **Dataset** | **Kind** | **Samples and reads** | **Truth** | **Used for** | **Availability** |
|---|---|---|---|---|---|
| The held-out collection | synthetic, in the HEK293 background run | 4,879 planted transcripts (2,160 real in 24 classes, 619 decoys in 13 classes, 2,100 wild-type twins); 223,201 reads | the planted set | the blind benchmark, scored once | unseen until the peer-reviewed article (Appendix C) |
| The rehearsal collection | synthetic, the same design at other seeds | 4,879 planted transcripts; 222,110 reads | the planted set | tuning Autoref 1.8 and 1.9 and the four assemblers | rebuilt from its recipe in the benchmark |
| The earlier tuning collection | synthetic, the earlier 17 classes | 1,080 planted transcripts | the planted set | tuning Autoref 1.8 and 1.9 and the four assemblers | rebuilt from its recipe in the benchmark |
| The mouse collection | synthetic, on an in-house mouse liver direct RNA run (RNA002) | 2,160 real planted transcripts; 221,391 reads | the planted set | the species test (control) | rebuilt from its recipe in the benchmark; its background run public in SRA, BioProject PRJNA1188790 (Santos-Rodriguez et al. 2026) |
| The *Arabidopsis* collection | synthetic, on an in-house *Arabidopsis thaliana* Col-0 direct RNA run (RNA004) | 2,160 real planted transcripts; 220,276 reads | the planted set | the species test | rebuilt from its recipe in the benchmark; its background run in-house, released upon publication |
| The background run | real, HEK293 direct RNA | one run; 6,095,970 reads | none (the background) | the real background of every human collection | in-house data, released upon publication |
| TS9 | real, HEK293T direct RNA (RNA004) | four samples, 32,199 to 106,119 basecalled reads each | the 200 most expressed annotated transcripts, withheld from the annotation | the withheld-reference test | in-house data, released upon publication |
| LRGASP WTC11 | real, ONT direct RNA with SIRV-Set 4 spike-ins (Pardo-Palacios et al. 2024) | three replicates, pooled | RT-PCR outcomes of 168 isoforms; the 26 SIRV isoforms Lexogen’s annotation lacks | the other tools’ own data | ENCODE ENCSR392BGY |
| LRGASP mouse ES cells | real, ONT direct RNA with SIRV-Set 4 spike-ins (Pardo-Palacios et al. 2024) | three replicates, pooled | the 26 SIRV isoforms Lexogen’s annotation lacks | the other tools’ own data | ENCODE ENCSR369OLY |
| LongBench H1975 | real, ONT direct RNA (RNA004) with sequin and SIRV spike-ins (You et al. 2026) | two runs; 9,848,343 and 20,890,599 reads | the spike-ins | spike-ins in a cancer line, with the other tools | ENA SRR30947490; SRR31770145 |

ENA, the European Nucleotide Archive; ENCODE, the Encyclopedia of DNA Elements; ES, embryonic stem; LRGASP, the Long-read RNA-seq Genome Annotation Assessment Project; ONT, Oxford Nanopore Technologies; RNA002 and RNA004, Oxford Nanopore’s direct RNA chemistries; RT-PCR, reverse transcription PCR; SIRV, Lexogen’s spike-in RNA variants; SRA, the Sequence Read Archive; TS9, the withheld-reference test on HEK293T.

### 2.5 Other tools tested

We compared Autoref with four reference-guided assemblers, StringTie2 (Kovaka et al. 2019), FLAIR (Tang et al. 2020, Tang et al. 2024), IsoQuant (Prjibelski et al. 2023) and Bambu (Chen et al. 2023), and with LINDTIE (https://github.com/DavidsonGroup/LINDTIE), a caller of aberrant transcripts, each at the release named in Table 1. Each assembler ran from one fixed command line, the same on every dataset, on the same genome alignment, annotation and genome as Autoref: StringTie2 in its documented long-read mode (-L -G), IsoQuant and Bambu at their defaults, and FLAIR at --support 1 with every model kept (its default is 3) (Appendix B). LINDTIE ran in two designs: against a control, the wild-type twins in the same background run, and on the case alone, with its cancer-gene filter (*single-sample*). The figures keep the pre-specified label for the first, *design B*; it is the only design of that name that ran. Its assembler, RNA-Bloom2 (Nip et al. 2023), is not deterministic, so each LINDTIE number comes from a single draw; on the held-out collection no second draw was run after the result was seen.

### 2.6 How the calls were scored

One scorer, fixed before the blind run, scored every output on the synthetic collections (Appendix D). The *overlap rule* was pre-specified for transcript models. Under it, a call is credited to at most one planted transcript on its chromosome and strand. Of the planted transcripts that share at least 30% of the call’s exonic length, the call is credited to the one with which it shares the largest fraction of their combined exonic bases (the highest Jaccard index). A call credited to a wild-type twin, or to no planted transcript, is *unmatched*. Precision is the share of a tool’s calls credited to a real planted transcript, recall the share of real planted transcripts recovered, and F1 their harmonic mean. Several calls credited to one real planted transcript all count in precision. Recall counts every real planted transcript, with or without a read, where the pre-specified plan counted only those with a read; counting them all lowers a tool’s overall recall by at most 0.008.

Some tools also report annotated transcripts, under the annotation’s identifiers or their own. The *novel view* leaves out the calls whose identifier names an annotated transcript, the echoes of the reference. IsoQuant and Bambu were scored in the novel view, as pre-specified, and the others on all their calls, on the premise that FLAIR writes no echoes; on the held-out collection 1,916 of FLAIR’s 3,989 calls were echoes (Table A2). A model that only re-states an annotated chain, a *re-stating model*, stays in the novel view under the tool’s own identifier. Every StringTie2 model carries an identifier of StringTie2’s own, as do some FLAIR models. After the blind run we therefore also bounded each tool’s F1 with every re-stating model removed (Appendix E).

MINTIE’s classes were scored under MINTIE’s own *gene-level rule* (Cmero et al. 2021): a call recovers a planted variant when it overlaps the planted gene, once re-stating models are excluded. Where an exon chain can show the variant itself, the stricter *feature rule* asks the call to carry the planted feature: within 10 bp or, for an extended or a novel exon, with an exon over at least half of it. A chain cannot show an insertion, a duplication, an inversion or a fusion between contigs. The calls on a decoy class give its false-positive rate.

### 2.7 Development, tuning and the blind test

Releases 1.8 and 1.9 of Autoref were tuned on the two tuning collections alone, which served as their training data. We scored 30 configurations there, candidate rule sets and builds, and judged each by the scorer’s precision, recall and decoy calls, class by class, on both collections. Some rules were designed upon the analysis of earlier scores, so the tuning was iterative and adaptive. Development stopped with release 1.9.0, whose operating point was chosen from its results on the tuning collections. The held-out collection then served as the test data. Its design is that of the rehearsal collection, but it was drawn at new seeds, and all tools tested were blinded to it.

Throughout this article, *set in advance* or *pre-specified* means fixed before the held-out collection’s ground truth had been seen, scored or otherwise analysed. Each tool and each Autoref output then ran once on the held-out collection; Appendix C discloses three facts that bear on that run’s blindness. The collection was not scored again, and no output was added, re-run or re-tuned. A few analyses were defined only after that scoring had been seen, such as the bound without re-stating models. They reuse the same tables, do not update any score, and the text marks them as made after the blind run. The other tools were not tuned for the blind run: each ran from one fixed-environment (“fixed”) command line set before Autoref 1.8 and 1.9 were tuned. Their tuned command lines were used afterwards, within Autoref’s own tuning budget, as described below.

### 2.8 Real reads and spike-ins

To test Autoref on real reads with a known answer, the withheld-reference test (TS9) used four HEK293T direct RNA samples, two each from the light (LP) and heavy (HP) polysome fractions (two cell culture replicates). The 200 annotated transcripts of the primary assembly to which INDEGRA gave most reads were removed from the Ensembl release 109 sequences and annotation that INDEGRA and every tool read. A call was taken to recover a withheld transcript when it carried its exact intron chain on its chromosome and strand (for a single exon, a reciprocal overlap of at least one half). These samples, and H1975 below, ran through our DRS pipeline. Autoref ran at the pipeline’s default, with its filter off, and the four assemblers at their fixed command lines (Appendix F; Table A3). The operating point is taken there as the default run’s calls that pass the filter.

We also used the data of the other tools: LRGASP’s direct RNA of human WTC11 and mouse embryonic stem cells (Pardo-Palacios et al. 2024). In this case, Autoref ran at its operating point without retuning, each assembler at its fixed command line, and FLAIR, IsoQuant and Bambu also with the parameters of their LRGASP entries. We withheld from the guide the 26 SIRV isoforms that Lexogen’s incomplete annotation lacks and scored them by intron chain (Table A4). LRGASP’s RT-PCR targets in WTC11 were judged by LRGASP’s own test (Table A5). LongBench’s two direct RNA runs of H1975 cells (You et al. 2026) carry sequin and SIRV spike-ins absent from the annotation. They ran through our pipeline’s default with Autoref 1.9.3 for every read, whereas LongBench’s analyses kept reads of quality 10 or more; the assemblers ran at their fixed command lines and with their authors’ parameters. Here recall counts the multi-exon spike-in transcripts that at least two reads carry whole in a run, and precision the multi-exon models on the spike-in contigs. On the spike-in contigs every call passed the filter.

Finally, each assembler was tuned on the two tuning collections with 21 to 25 scored configurations each, against Autoref’s 30. It then ran at its fixed and at its tuned command line on two collections of the same design, built afterwards on two of our own direct RNA runs: a liver run (RNA002) of adult male C57BL/6J mice, published with (Santos-Rodriguez et al. 2026), and a run (RNA004) of flower buds of *Arabidopsis thaliana* Col-0 plants (Appendix F). On these two collections the pre-specified novel view did not remove anything, because it looked for human transcript identifiers. We therefore scored both a second time, with a novel view that recognises each collection’s own transcript identifiers. This second scoring was added after the first scoring of the *Arabidopsis* collection had been seen.

### 2.9 Statistical analysis

Autoref and the tools it is compared with are discovery tools, not classifiers: they do not make a decision on each planted transcript. Each output writes its own set of calls (transcript models, or junction or variant calls), with numbers that differ from one tool to another. We then match these calls to the planted rows (Section 2.6). Every statistic therefore counts either calls (precision) or planted rows (recall, the recovery of a class and the false-positive rate of a decoy class). Each interval given for a precision, a recall, a per-class recovery or a false-positive rate is the 95% Wilson score interval of that proportion (Wilson 1927), with the number of calls or of planted rows as its n.

Two tools are scored on the same planted transcripts, so their recalls are paired, while their precisions are computed on different sets of calls; a formal comparison would need a paired test for the first and a two-sample test for the second. Instead, we judge two tools different only when their 95% intervals do not overlap, which is a highly conservative descriptive criterion. Intervals that overlap do not show that two tools are equal. F1 is not a proportion of calls or of rows, so it has no Wilson interval, and none is reported.

To ask whether a tool ranks real calls above decoys, we took the area under the receiver operating characteristic curve (ROC area) as the Mann-Whitney U statistic of each output’s ranking score, real against decoy calls, with 95% percentile intervals from a stratified bootstrap of 10,000 resamples (Efron and Tibshirani 1993) (Table A6). The comparisons are descriptive: none yields a P value, and there was no correction for multiple testing. Recall was not broken down by transcript length or GC content, or by read depth on the synthetic collections; recovery by read support is given for H1975’s spike-ins.

### 2.10 Implementation

Autoref is a static executable written in D and compiled with LDC (https://github.com/ldc-developers/ldc). Release 1.9.4, which is distributed, is based on 1.9.3, and both give the same outputs as 1.9.0 in their release tests. A run needs INDEGRA’s allocation and integrity tables (Section 2.1). INDEGRA 1.2.0, which prepared the synthetic collections, is public (Cleynen et al. 2024). The builds that prepared the real reads, INDEGRA 1.3.11 and T2GD 1.21.3, are in-house versions, which their released successors supersede or will supersede (T2GD 1.22.0 is released).

## 3 Results

### 3.1 The held-out benchmark

On the held-out collection, scored blind, Autoref’s operating point gave the best balance of precision and recall: the highest F1 of all the outputs scored, in either view, with few calls on decoys (Fig. 3B). IsoQuant and Bambu were more precise at lower recall, and StringTie2 recovered more planted transcripts with less precision.

**Figure 3.**
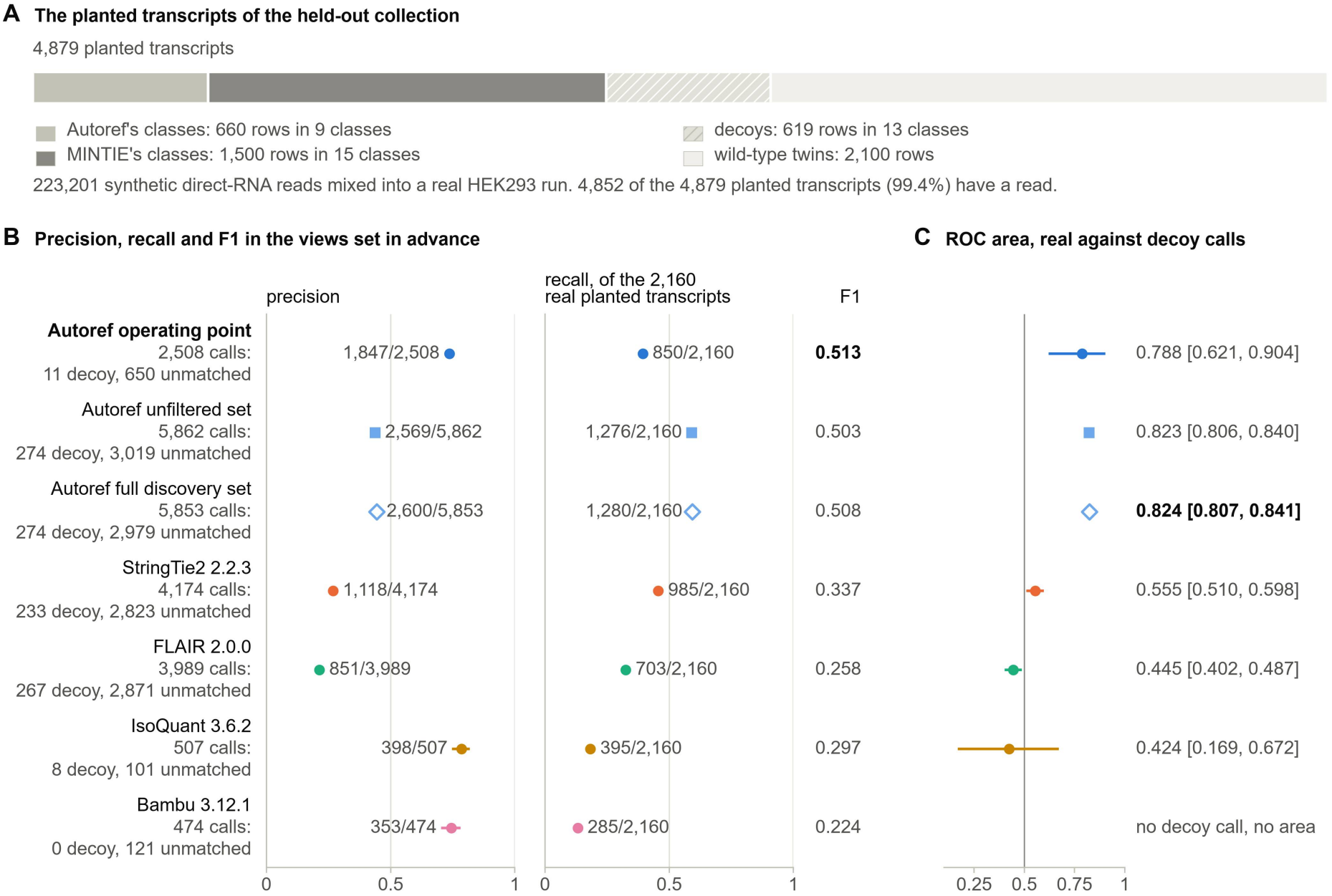
The benchmark on the held-out collection. **(A)** The 4,879 planted transcripts of the held-out collection by family (Autoref’s classes, 660 in 9 classes; MINTIE’s classes, 1,500 in 15 classes; decoys, 619 in 13 classes; wild-type twins, 2,100); 4,852 (99.4%) have a read. **(B)** Precision and recall of each output, with 95% Wilson intervals and counts, and F1. Autoref’s three transcript-model outputs are drawn in the blues that mark Autoref’s outputs in this and the later figures (the operating point, mid blue dots; the unfiltered set, light blue squares; the full discovery set, light blue open diamonds). StringTie2 and FLAIR are scored on all their calls. IsoQuant and Bambu are scored without the calls whose identifier names an annotated transcript. FLAIR’s F1 so scored is 0.345 (not drawn). Recall is over the 2,160 real planted transcripts. Under each name are its calls, then its decoy calls and its unmatched calls. A decoy call is credited to a planted decoy. An unmatched call is credited to no real planted transcript and to no decoy: its best match is a wild-type twin, or no planted transcript on its chromosome and strand shares at least 30% of the call’s exonic length (Methods). **(C)** Area under the ROC curve of each output’s calls on real planted transcripts against decoys, with its 95% bootstrap percentile interval. The vertical line marks 0.5. Bold, the full discovery set. Releases as in Table 1. F1, the harmonic mean of precision and recall; ROC, receiver operating characteristic.

At its operating point Autoref made 2,508 calls, at a precision of 0.736 [0.719, 0.753] (1,847 credited to a real planted transcript) and a recall of 0.394 [0.373, 0.414] (850 of 2,160 real planted transcripts), for an F1 of 0.513. Of the other tools, StringTie2 had the highest F1 in the pre-specified views. It made 4,174 calls at 0.268 [0.255, 0.281] (1,118 credited) and 0.456 [0.435, 0.477] (985 recovered, more than the operating point, with non-overlapping 95% intervals), for 0.337. The operating point’s 1,847 credited calls fell on 850 planted transcripts, StringTie2’s 1,118 on 985. FLAIR reached 0.258, or 0.345 without its 1,916 echoes of the reference. IsoQuant and Bambu, scored without their echoes, were more precise, at 0.785 [0.747, 0.819] (398 of 507) and 0.745 [0.704, 0.782] (353 of 474), for F1 of 0.297 and 0.224. Autoref’s advantage holds when every re-stating model is removed, as the scoring’s own filter does for the gene-level rule (2,913 of StringTie2’s 4,174 calls, 3,135 of FLAIR’s 3,989 and 10 of the operating point’s 2,508). A bound computed after the blind run puts the F1 at 0.511 for the operating point, against StringTie2’s 0.434 to 0.460, FLAIR’s 0.274 to 0.296, IsoQuant’s 0.274 to 0.275 and Bambu’s 0.224. The bound uses that scoring’s tables and scores nothing again (Appendix E).

Only 11 of the operating point’s calls matched a planted decoy, against 233 of StringTie2’s and 267 of FLAIR’s (140 in the novel view); 8 of IsoQuant’s novel calls and none of Bambu’s did. Without re-stating models, StringTie2’s 211 and FLAIR’s 228 planted decoys called fall to 8 and 17, the operating point’s 8 to 6 and IsoQuant’s 8 to 1.

The calls that matched neither a real planted transcript nor a decoy are unmatched: 650 of the operating point’s 2,508, against 2,823 of StringTie2’s 4,174 and 2,871 of FLAIR’s 3,989, and 101 and 121 of IsoQuant’s and Bambu’s novel calls. An unmatched call’s best match is a wild-type twin, or no planted transcript shares at least 30% of its exonic length. As the genome alignment holds synthetic reads alone (Section 2.4), every unmatched call built from it arises from them. These calls were not classed further, and each counts against its tool’s precision (Fig. 3B).

Under the pre-specified overlap rule, every call credited to a real planted transcript counts in precision, so several calls on one planted transcript all count. The operating point’s 1,847 credited calls fall on 850 planted transcripts, so 997 of them are second or later calls on a transcript already credited, against 133 of StringTie2’s 1,118. Counted with one credited call per recovered transcript, in an analysis made after the blind run (Appendix E), the operating point’s F1 is 0.364, against at most 0.311 for the other tools (StringTie2). Only when re-stating models are also removed does StringTie2 lead, at 0.434 against 0.363. Autoref’s own calls show why. Of its 2,508 calls, 741 lie beside a better-supported call of its own as a part of its chain, a single exon, or a copy whose splice sites lie 1 to 20 nt off; 439 of them are 3′ fragments (Appendix E).

The filter trades recall for precision. Without it, the unfiltered set and the full discovery set reached recalls of 0.591 [0.570, 0.611] and 0.593 [0.572, 0.613], at precisions of 0.438 [0.426, 0.451] and 0.444 [0.432, 0.457] and with 274 decoy calls each (Table A2).

Ranking real calls above decoys did not set Autoref apart. The full discovery set’s ROC area was 0.824 [0.807, 0.841] on 2,600 real and 274 decoy calls (Fig. 3C), its interval entirely above 0.5, but StringTie2’s interval also lay entirely above 0.5, at 0.555 [0.510, 0.598]; on the rehearsal collection the two had scored 0.812 [0.794, 0.830] and 0.520 [0.473, 0.565].

### 3.2 Planted classes, decoys and fusion junctions

Class by class, the operating point led on most splice and structural variants and made few decoy calls, and on the three pre-specified fusion classes its junction calls recovered, at gene level, more than twice as many partnered fusions as LINDTIE’s one draw (Fig. 4). The operating point led on four of MINTIE’s five splice classes and, at gene level, on the structural classes. It trailed FLAIR on exon skipping and another tool in seven of its nine own classes, and its junction calls recovered fewer fusions to an intergenic block than FLAIR’s models.

**Figure 4.**
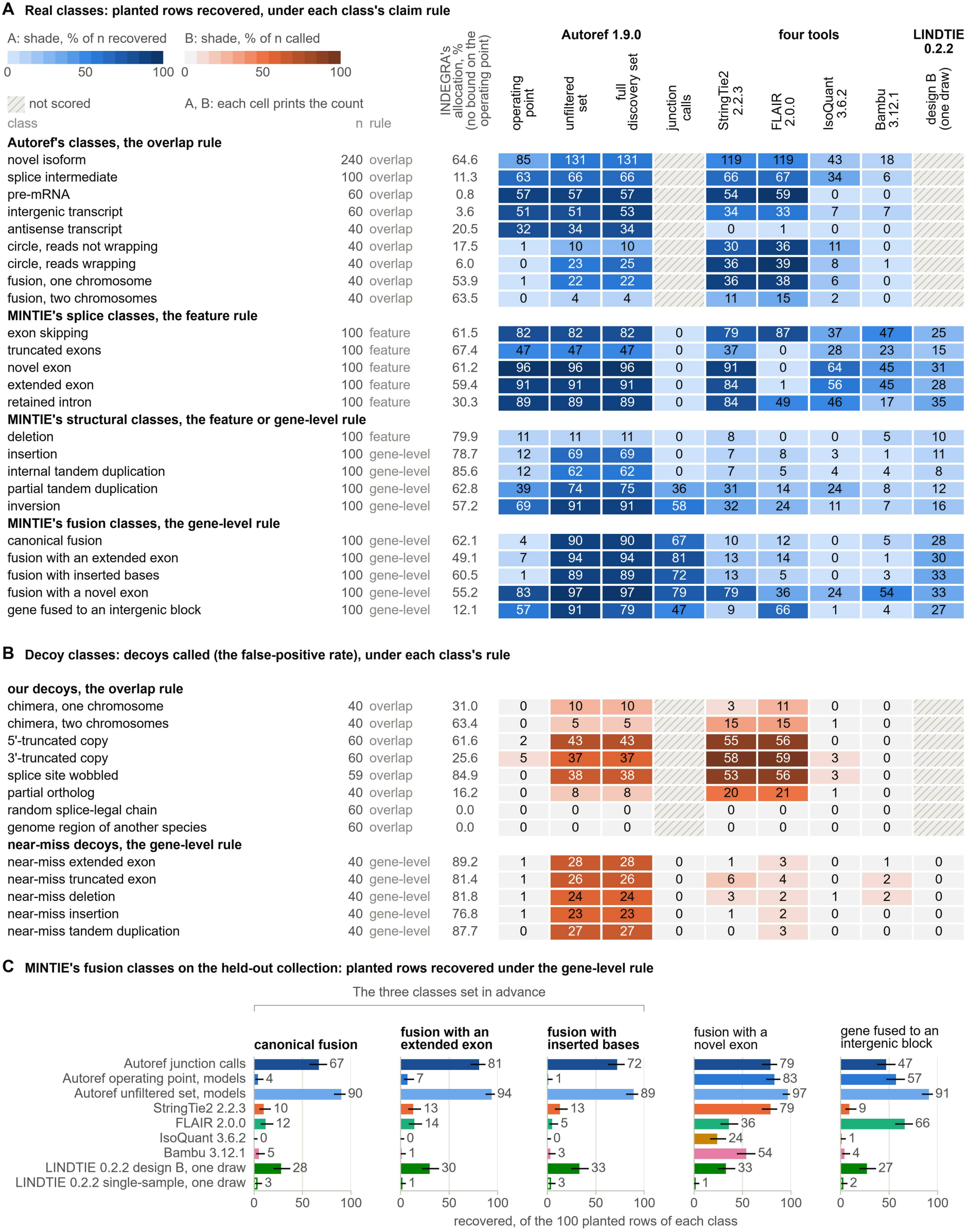
Every planted class of the held-out collection against every output, and the planted fusion classes. **(A, B)** Each row is a class of the held-out collection, with its number of planted transcripts (n) and the pre-specified rule for its claim. The overlap rule scores Autoref’s nine classes and Autoref’s eight decoy classes, each output in its pre-specified view (IsoQuant and Bambu without the calls whose identifier names an annotated transcript). The feature rule asks for the planted feature within 10 bp or, for an extended or novel exon, a model exon over at least half of it. It scores MINTIE’s splice classes and its deletion class. MINTIE’s gene-level rule scores its other structural and fusion classes and the near-miss decoys. Each column is an output: Autoref 1.9.0’s operating point, unfiltered set, full discovery set and junction calls, the four tools and LINDTIE 0.2.2 design B, one draw. Each cell prints a count: the planted transcripts recovered **(A)** or the decoys called **(B)**. Its shade gives that count as a percentage of the class’s n (scales at top left). The first column gives the share of the class’s synthetic reads that INDEGRA allocated (151,386 of 223,201 over all). That share bounds only Autoref’s transcript-space path (Methods 2.2), not the permissive re-alignment or the operating point. Hatched cells are not scored: the junction calls and LINDTIE write no transcript model, which the overlap rule needs. The junction calls are the operating point’s split-read records. LINDTIE design B (the case against a control) is one draw. Under the feature rule it is scored by its breakpoint rule (both sides within 10 bp of the planted breakpoint). Each cell’s 95% Wilson interval is given with the benchmark (Data availability). **(C)** MINTIE’s five fusion classes on the held-out collection, 100 planted fusions each, recovered under the gene-level rule, the planted block counting as a gene. A junction call recovers a planted fusion when either end lies in a planted gene. A transcript model recovers it when its span overlaps one, once re-stating models are removed. Bars: the junction calls (dark blue) and the models of Autoref 1.9.0’s operating point, the models of its unfiltered set (the blues of Fig. 3), the four tools, and LINDTIE 0.2.2 in design B (the case against a control) and single-sample, one draw each. INDEGRA’s allocation, 12.1 to 62.1% of these classes’ reads, bounds only Autoref’s transcript-space path. Lines, 95% Wilson intervals. Bracket, the three pre-specified fusion classes. Autoref’s junction calls and the assemblers read the genome alignment of the collection’s synthetic reads alone; LINDTIE’s design B read those reads within the whole background run. In a post hoc check on the rehearsal collection, the junction calls made with the background run in their genome alignment recovered as many planted fusions in each class as without it (Appendix B). Releases as in Table 1. Abbreviations: mRNA, messenger RNA; n, planted transcripts of a class.

On four splice classes, scored under the feature rule, the operating point tied for the best with Autoref’s other two transcript-model outputs, its interval overlapping StringTie2’s on each (Fig. 4A; every class’s intervals are given with the benchmark, Data availability). On exon skipping it recovered 82 of 100 planted transcripts (82.0% [73.3, 88.3]) against FLAIR’s 87 (87.0% [79.0, 92.2]).

MINTIE’s five structural classes are reported at gene level, since a transcript model cannot show most of these variants. On the deletion, insertion, internal tandem duplication, partial tandem duplication and inversion classes the operating point recovered 39, 12, 12, 39 and 69 of the 100 planted transcripts, against at most 29, 11, 8, 31 and 32 for any other tool, LINDTIE’s one draw included, with non-overlapping 95% intervals only on inversions. Under the pre-specified feature rule for the deletion class, the operating point recovered 11 deletions on the held-out collection, against at most 10 for any other tool (LINDTIE’s draw, by its breakpoint rule), and 7 against LINDTIE’s 10 on the rehearsal collection. Autoref labels no model as a deletion, an insertion or a duplication. By its breakpoint rule LINDTIE’s draw recovered 10 of the 100 insertions, Autoref’s junction calls none.

The operating point rarely took a near-miss decoy for a variant. On each of the five near-miss decoy classes it called at most 1 of 40 decoys under the gene-level rule (2.5% [0.4, 12.9]; Fig. 4B), within the pre-specified bound of 10%. Over the five classes it called 4 decoys, IsoQuant 1, LINDTIE none and Bambu 5. Of Autoref’s eight decoy classes, scored under the overlap rule, it called decoys in only two: 2 of 60 5′-truncated copies (3.3% [0.9, 11.4]) and 5 of 60 3′-truncated copies (8.3% [3.6, 18.1]).

Among Autoref’s own classes, another tool led in the circles, the fusions, pre-mRNA, novel isoforms and splice intermediates (Fig. 4A). On novel isoforms the operating point recovered 85 of 240 (35.4% [29.6, 41.7]) against StringTie2’s and FLAIR’s 119 (49.6% [43.3, 55.9]), and on splice intermediates 63 of 100 (63.0% [53.2, 71.8]) against FLAIR’s 67 (67.0% [57.3, 75.4]). At the operating point, Autoref reports circles and fusions through its junction calls. The overlap rule, however, asks a model only to share exonic bases with the planted transcript, so an assembler’s collinear model over their exons is credited with them. The junction calls were scored on these classes on the tuning collections alone. On the rehearsal collection and the earlier tuning collection in turn, they recovered 23 and 25 of 40 circles whose reads wrap, no other circle, and 14 and 11 of 40 two-chromosome fusions. StringTie2’s and FLAIR’s models recovered 33 to 39 of the circles whose reads wrap, 32 to 35 of the other circles and 13 or 14 of the two-chromosome fusions under the overlap rule. Of the 40 one-chromosome fusions the operating point recovered 1 and the unfiltered set 22, the difference being the precision filter’s refusals, against StringTie2’s 36 and FLAIR’s 38; on pre-mRNA it recovered 57 of 60 against FLAIR’s 59.

On MINTIE’s five fusion classes, the junction calls and the unfiltered set’s models both outperformed LINDTIE’s draws (Fig. 4C). The tools read different inputs here: Autoref’s junction calls and the assemblers read the genome alignment of the collection’s 223,201 synthetic reads, while LINDTIE’s design B read those reads within the whole background run, among its 6,095,970 real reads (Appendix B). On canonical fusions, fusions with an extended exon and fusions with inserted bases, scored at gene level, the junction calls recovered 67, 81 and 72 of 100, against 28, 30 and 33 for LINDTIE’s one draw against a control. Each of their 95% Wilson intervals lay above LINDTIE’s, and 67, 79 and 72 of them had both ends within 10 bp of the planted breakpoints. The unfiltered set’s models recovered 90, 94 and 89, but called 128 of 200 near-miss decoys. The operating point’s transcript models recovered 4, 7 and 1, because the precision filter refuses the partial models in the partner genes. On a gene fused to an intergenic block, the junction calls recovered 47 against FLAIR’s 66 and the unfiltered set’s 91. A further draw, on the rehearsal collection alone and outside the pre-specified outputs, ran LINDTIE’s single-sample design without its cancer-gene filter. It recovered 77, 80 and 73 of 100 on these classes under the gene-level rule, against the junction calls’ 65, 78 and 83, but it called 55 of 200 near-miss decoys, and the junction calls none.

Because LINDTIE read the background run and the junction calls did not, we repeated the junction calls post hoc on the rehearsal collection with the background run in their genome alignment (Appendix B). Every earlier call was made again. On the three pre-specified fusion classes they still recovered 65, 78 and 83 of 100 at gene level, against LINDTIE’s 28, 32 and 40 in one rehearsal draw of design B and 24, 35 and 41 in the other, each 95% Wilson interval still above both draws’. The 158 calls the background added hit 1 of 200 near-miss decoys at gene level, against 0 of 200 without it and 0 and 0 of 200 for LINDTIE.

### 3.3 Withheld reference transcripts in real reads

On real HEK293T reads, Autoref with its filter off recovered most of the transcripts withheld from the reference. Of those whose chain the annotation no longer carried, it recovered more than any assembler in three of the four samples. StringTie2 and FLAIR recovered more of the 200 than the operating point in every sample, and IsoQuant and Bambu had a larger share of withheld transcripts among their novel calls. Recovery asks the exact intron chain, whatever the ends, yet both ends lay within 50 bp of the transcript’s in 283 of the default run’s 526 chain matches (samples summed), and 221 of the operating point’s 428. Of the 200 withheld transcripts, 167 have a chain that the remaining annotation lacks, and 33 keep theirs (whole or in part) in a sibling the annotation still carries.

In our pipeline’s default run, Autoref recovered 125 to 146 of the 200 per sample (Fig. 5A), against 142 to 146 for StringTie2 and at most 123 for FLAIR, IsoQuant and Bambu. Of the 167 whose chain the annotation lacks, the default run recovered 120 to 138 per sample against StringTie2’s 124 to 127, more in three of the four samples, and more than FLAIR, IsoQuant and Bambu in every sample. The operating point recovered 98 to 115 of the 200 and 95 to 109 of the 167 per sample, from far fewer calls. That is fewer than StringTie2 on both counts and FLAIR on the 200 in every sample, but more than FLAIR on the 167 in three samples. Our pipeline’s default run also took 21.8 to 26.7 GiB per sample, against at most 5.2 GiB for an assembler (Table A3).

**Figure 5.**
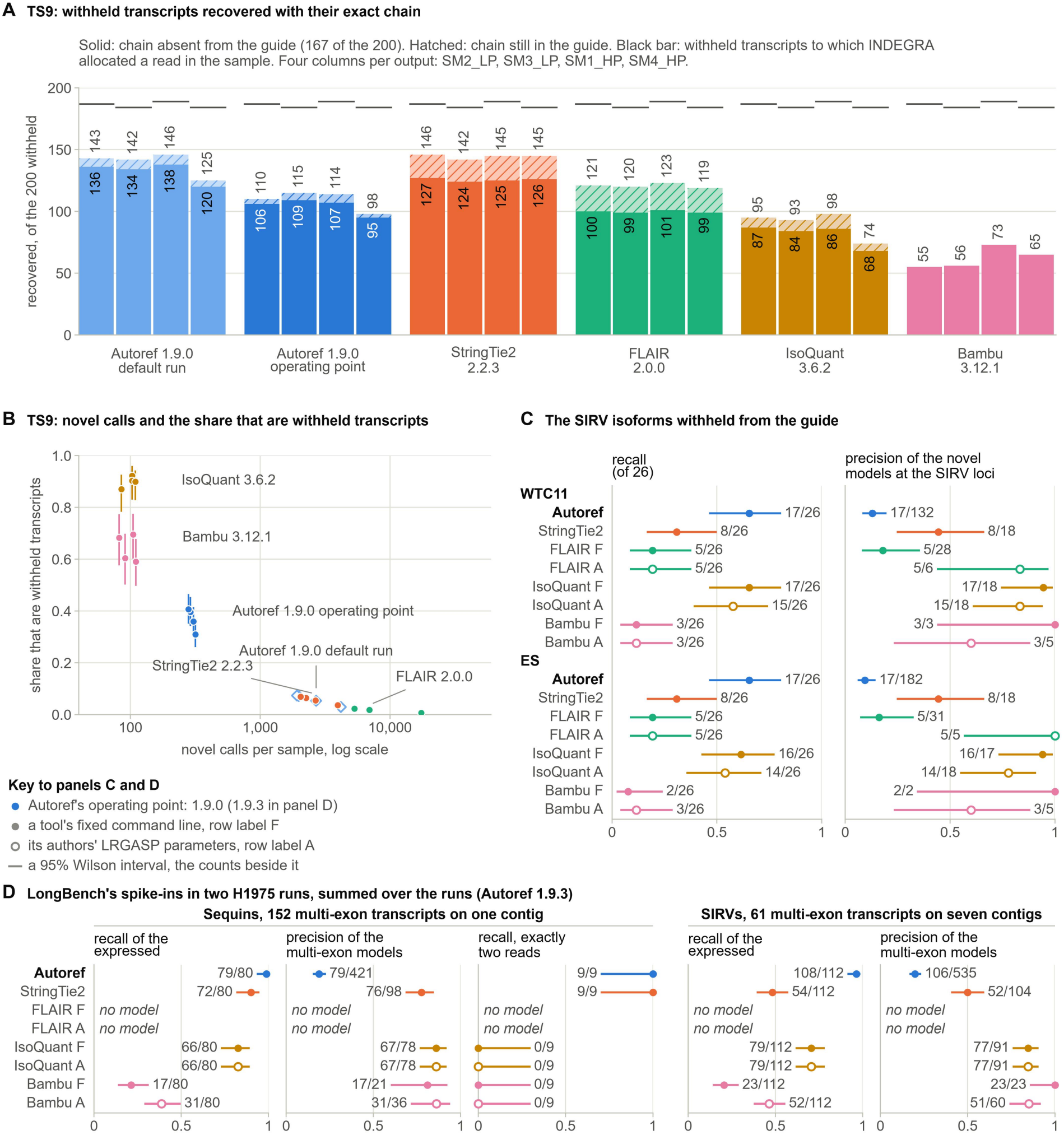
Withheld transcripts recovered on real reads, and spike-in transcripts in public data. TS9 (Table 2) is HEK293T direct RNA: four samples, two each from the light (LP) and heavy (HP) polysome fractions. The 200 most expressed annotated transcripts were withheld from the annotation given to every tool (the guide). A novel call recovers a withheld transcript when it carries the transcript’s exact intron chain or, both single-exon, overlaps it reciprocally by at least one half. **(A)** Withheld transcripts recovered per output and sample (Autoref’s outputs in the blues of Fig. 3). Solid, those whose chain is absent from the guide (167 of the 200). Hatched, those whose chain another guide transcript carries (33). Black bar, the withheld transcripts to which INDEGRA, run with the full annotation, allocated at least one of the sample’s reads. The default run is our pipeline’s default with Autoref 1.9.0: the full discovery set’s paths without its intergenic minimum (Appendix F). The operating point is the default run’s calls that pass the precision filter. **(B)** Novel calls per sample against the share of them that are withheld transcripts, with 95% Wilson intervals. The share is a minimum for precision, because a call not withheld may be a true isoform. Table A3 gives the counts by sample and output. **(C)** Autoref 1.9.0 on LRGASP’s direct RNA of human WTC11 and mouse embryonic stem (ES) cells. Left, recall of the 26 withheld SIRV isoforms. Right, the precision of the novel models at the SIRV loci (Table A4). Lines, 95% Wilson intervals. Blue, Autoref’s operating point. Filled circles, each tool’s fixed command line (row label F). Open circles, its authors’ LRGASP parameters (row label A). StringTie2 has one row. **(D)** LongBench’s spike-ins in two H1975 runs, Autoref 1.9.3, summed over the runs. A transcript is expressed when at least two reads carry it whole, Autoref’s own support minimum. The sequins are 152 multi-exon transcripts on one contig, and the SIRVs 61 on seven contigs. The annotation lacks both. For the sequins, recall is also drawn over the expressed transcripts that exactly two reads carry whole. No SIRV has exactly two reads. IsoQuant’s two command lines gave the same counts, and FLAIR made no model (Appendix F). INDEGRA allocated 15.7 to 63.2% of each TS9 sample’s read records. That share bounds only Autoref’s transcript-space path. On LRGASP’s reads (C), the run’s record states the operating point’s calls as calls of the genome-space path. On TS9, the four tools’ fixed command lines read the genome alignments of an earlier run of the pipeline. Those alignments contain the same records in the same order as those Autoref read (Appendix F). Releases as in Table 1. LRGASP, the Long-read RNA-seq Genome Annotation Assessment Project; SIRV, Lexogen’s spike-in RNA variants.

Because HEK293T cells express isoforms that the annotation lacks, the share of novel calls that are withheld transcripts gives only a minimum for precision (Fig. 5B). At the operating point it ran from 0.309 [0.261, 0.362] (98 of 317) to 0.407 [0.351, 0.466] (114 of 280) per sample, above the default run’s (0.030 to 0.074), StringTie2’s and FLAIR’s in every sample, and below those of IsoQuant and Bambu, which wrote fewer calls (Table A3).

An analysis made after these results (Appendix F) traced most of the operating point’s misses to two causes. Of its 251 misses among the 167 transcripts whose chain the annotation lacks (summed over the samples), 111 were right models of the default run that the precision filter refused, 90 of them by its 20 bp minimum. Of the other 140, the largest group were 3′ fragments: the reads stopped short of the 5′ end, and Autoref built only the transcript’s end. The filter’s cost is clearest on the 38 withheld transcripts that differ from their closest remaining isoform by 1 to 19 bases. Of these, the default run recovered 73.0% and StringTie2 75.7%, the operating point 47.4%, and IsoQuant and Bambu 13.8% and 3.9%, against 75.6% and 58.7% at 50 to 99 bases: part of their precision comes from rarely calling a near copy of an annotated isoform.

### 3.4 Public data with a known truth

Spike-ins are synthetic RNAs whose isoforms are all known, so they give a complete truth. We used four public spike-in sets: the SIRVs in LRGASP’s two cell lines, and the sequins and SIRVs in LongBench’s H1975 runs. On each, the operating point recovered at least as many of the expressed spike-in transcripts as any other tool. Its precision, however, was the lowest of the tools that made models, so its F1 trailed the best tool’s on all four sets: 0.163 to 0.329 against 0.744 to 0.842. On LRGASP’s two cell lines, we withheld from the guide the 26 SIRV isoforms that Lexogen’s incomplete annotation lacks (Fig. 5C). Autoref recovered 17 of them in each (0.654 [0.462, 0.806]): as many as IsoQuant at its fixed command line in WTC11, one more in ES cells, and more than any other tool or setting (Table A4). Only 17 of its 132 and 17 of its 182 novel models at the SIRV loci matched a withheld isoform (0.129 [0.082, 0.197]; 0.093 [0.059, 0.144]), the lowest of any tool or setting, against 0.944 [0.742, 0.990] (17 of 18) and 0.941 [0.730, 0.990] (16 of 17) for IsoQuant at its fixed command line. Autoref’s F1 was 0.215 and 0.163, against 0.773 and 0.744 for that IsoQuant run, which was the best. With Lexogen’s complete annotation as the guide, Autoref still wrote 32 and 50 models there, none of them a SIRV isoform.

Most of Autoref’s unmatched calls at the SIRV loci are satellites of a discovery: 89 (77.4% [68.9, 84.1]) and 121 (73.3% [66.1, 79.5]) of the 115 and 165 unmatched calls lie on a withheld isoform that Autoref also called, as a part of its chain or with splice sites 1 to 20 nt from its own (Appendix F). Autoref compares each call with the guide annotation alone, so a discovered isoform does not absorb its own fragments or near copies. Removing every such satellite would leave 17 of 43 and 17 of 61 models matching, recall unchanged, still below IsoQuant at its fixed command line.

Autoref’s models also carried the most novel isoforms supported by RT-PCR. LRGASP tested 168 WTC11 isoforms by targeted RT-PCR and published each outcome (Pardo-Palacios et al. 2024). Autoref’s models carried 28 of the 82 novel targets that the experiment supported (0.341 [0.248, 0.449]), the most of any model set, though the intervals of six others overlap Autoref’s, among them FLAIR’s at its fixed command line with 25 (0.305 [0.216, 0.411]; Table A5).

On LongBench’s two H1975 runs (Fig. 5D sums them), a transcript counted as expressed when at least two reads carry it whole. That is Autoref’s own calling minimum, so on the sequins recall and F1 partly measure that threshold, in Autoref’s favor, and precision is the informative comparison. Autoref recovered at least as many sequins as any tool or setting, 11 of 11 and 68 of 69. The next best, StringTie2, recovered 8 and 64, with overlapping 95% intervals. Autoref recovered more SIRVs than any tool or setting, 54 of 56 in each run. The next best, IsoQuant, recovered 40 and 39, with non-overlapping 95% intervals. Its precision was the lowest of the tools that made models: 0.163 [0.127, 0.207] to 0.297 [0.175, 0.458] of its multi-exon models on the spike-in contigs carried a spike-in chain, against 0.418 [0.297, 0.550] (StringTie2) to 1.000 [0.806, 1.000] (Bambu at its fixed command line) for every other tool’s run that made a model. Summed over both runs, Autoref’s F1 on the sequins and SIRVs was 0.315 and 0.329, against IsoQuant’s 0.842 and 0.769, which remained the best. The spike-in annotations are complete, so these unmatched models cannot be isoforms they lack. Classed post hoc as at the SIRV loci, most are satellites of a discovery: 142 (77.6% [71.0, 83.0]) and 411 (69.9% [66.1, 73.5]) of the 183 and 588 in the two runs, 82.2% and 80.9% on the SIRVs and 50.0% and 60.4% on the sequins (Appendix F). FLAIR made no model on any spike-in contig, a measured zero whose cause is its read correction (Appendix F).

### 3.5 Other tools at tuned parameters and two further species

Returning to simulated data, Autoref’s lead on the held-out collection (Section 3.1) held on two further species and against tuned assemblers. On collections built with the same generator on mouse and *Arabidopsis* backgrounds, the operating point’s F1 stayed above that of every other tool, whether that tool ran at its fixed or its tuned command line. Unless stated otherwise, the numbers below come from a second scoring, added after the *Arabidopsis* collection’s first results had been seen. The pre-specified novel view recognised only human transcript identifiers and so removed no echo on these annotations (Section 2.8); the second scoring recognises each collection’s own identifiers. It favours IsoQuant and Bambu: under the pre-specified scoring, the operating point’s lead was larger. The operating point’s F1 was 0.496 on mouse and 0.540 on *Arabidopsis*, against 0.407 and 0.437 for the best other tool, which turned out to be IsoQuant at its tuned parameters. IsoQuant and Bambu at their fixed command lines were more precise than the operating point, at recalls of at most 0.252 [0.234, 0.271] (545 of 2,160), while StringTie2 at both its command lines and the tuned Bambu recalled more, 0.459 to 0.484 on mouse and 0.481 to 0.565 on *Arabidopsis*, with non-overlapping 95% intervals. On *Arabidopsis* the operating point made 21 decoy calls, against 2 on mouse, and IsoQuant and Bambu at their fixed command lines 8 and 1. Its ROC area there was 0.603 [0.464, 0.734], an interval including 0.5, while the intervals of StringTie2 at both its command lines and of the tuned Bambu lie entirely above 0.5, at 0.556 [0.512, 0.599], 0.560 [0.516, 0.603] and 0.601 [0.574, 0.629]. Under the gene-level rule it also called 7 of 40 near-miss deletion decoys (17.5% [8.7, 31.9]), above the bound of 10% pre-specified for the held-out collection. StringTie2, FLAIR, IsoQuant and Bambu at their fixed command lines called 8, 8, 2 and 1. Under the pre-specified scoring, the tuned Bambu recalled more, 0.626 and 0.641, and, on mouse, Bambu at its fixed command line and the tuned IsoQuant also recalled more. Without re-stating models, bounded after scoring (Appendix E), the operating point’s F1 was 0.493 and 0.537 to 0.538, against at most 0.452 and 0.505 for StringTie2, the best of the other tools. Counted with one credited call per recovered transcript, after scoring (Appendix E), the operating point still led, at 0.353 and 0.365 against at most 0.298 and 0.343. Only with both, re-stating models removed and one call per transcript, did StringTie2 lead, at 0.427 and 0.483 against 0.351 and 0.363. LINDTIE was neither tuned nor run on these collections, and they still share the generator’s design, which the real-data tests above do not.

We later ran the newest release of each assembler (StringTie 3.0.3, FLAIR 3.0.1, IsoQuant 4.1.0 and Bambu 3.14.0) at the same fixed and tuned command lines on the two tuning collections and on these two. The order was unchanged: the operating point kept the highest F1 in all 44 comparisons that completed, the closest being FLAIR 3.0.1 on the earlier tuning collection (0.544 against 0.581). As with the earlier releases, IsoQuant and Bambu at their fixed command lines were more precise on the mouse and *Arabidopsis* collections under the second scoring (0.734 to 0.829, against the operating point’s 0.698 and 0.721). Bambu recalled more in five comparisons there, under either scoring (0.419 to 0.641, against 0.384 and 0.432), each time at a far lower F1 (0.041 to 0.386). Several of these releases ranked real calls above decoys with ROC-area intervals entirely above 0.5, whereas the operating point’s interval on *Arabidopsis* includes it (0.603 [0.464, 0.734]). On the *Arabidopsis* collection under the second scoring, StringTie 3.0.3 reached 0.557 at its fixed and 0.558 at its tuned command line, the tuned IsoQuant 0.680 and the tuned Bambu 0.589. On the tuning collections, IsoQuant 4.1.0 reached 0.715 tuned on the earlier tuning collection, and 0.752 tuned and 0.687 fixed on the rehearsal collection. On the tuning collections, FLAIR 3.0.1 and StringTie 3.0.3 recalled more on the earlier one and the tuned Bambu on the rehearsal collection, where IsoQuant and Bambu at their fixed command lines were also more precise.

## 4 Discussion

We have introduced Autoref, a tool that discovers and adds to a reference the transcripts that direct RNA sequencing reads reveal. In a blind test it did so with a higher F1 than four established assemblers: 0.513 for its operating point against at most 0.345 in either view, and 0.511 against at most 0.460 with re-stating models removed, a bound computed after the blind run. Counted with one credited call per recovered transcript, it still led (0.364 against 0.311). Only with re-stating models also removed did StringTie2 lead (0.434 against 0.363; Limitations). On the mouse and *Arabidopsis* collections it stayed ahead of every assembler, tuned or not. Its lead narrowed with re-stating models removed and held with one call counted per transcript, but with both together StringTie2 led (Appendix E). This advantage is one of balance, and it rests on synthetic collections. IsoQuant and Bambu at their fixed command lines, scored without their echoes of the reference, were more precise at lower recall (on the mouse and *Arabidopsis* collections, under the second scoring). StringTie2, and the tuned Bambu on those collections, recalled more, and StringTie2 also ranked real calls above decoys. On real data the picture is more complex. On all four spike-in sets the operating point’s F1 trailed the best tool’s, 0.163 to 0.329 against 0.744 to 0.842, at the lowest precision of the tools that made models. On HEK293T samples the default run recovered most withheld transcripts, though they were a low share of its novel calls (0.030 to 0.074), and StringTie2 recovered as many or more of the 200 in three of the four samples. StringTie2 and FLAIR recovered more than the operating point, and IsoQuant and Bambu had larger shares of withheld transcripts among their novel calls.

The spike-in tests differ from the others in what they ask. Sequins and SIRVs are synthetic genes on contigs of their own, with no homology to the human genome, and in H1975 the annotation covers none of these contigs (Appendix F). Their isoforms differ only by alternative splicing, starts and ends: none is a fusion, a back-splice or a structural variant. In H1975 each spike-in transcript is thus an isoform of an entirely unannotated gene, and at LRGASP’s SIRV loci an isoform of a gene that the guide annotates only in part; these tests measure how well a tool assembles new genes, or new isoforms of barely annotated ones, from their reads alone. They leave out the classes in which Autoref gained most on the synthetic collections. At gene level, its junction calls recovered more than twice as many partnered fusions as LINDTIE, and its operating point recovered the most planted transcripts of every structural class, from deletions and tandem duplications to inversions, against every other tool. These are the variants that matter most in cancer, where fusions and tandem duplications are frequent drivers and markers of disease (Mertens et al. 2015, Cmero et al. 2021), and they are what a collinear transcript model cannot express. Autoref keeps or refuses each call by comparing it with the annotation: the chain test refuses what is already annotated, and the precision filter compares each call with its closest annotated transcript. On a contig the annotation does not cover, the filter has nothing to compare with, and every call Autoref wrote on the H1975 spike-in contigs passed it, so there the operating point was its unfiltered output. Autoref also judges each call against the annotation alone, not against its own other calls, so the fragments and near copies of an isoform it has discovered are kept beside it. At LRGASP’s SIRV loci and on H1975’s spike-in contigs, most of Autoref’s unmatched calls were such satellites. Assemblers that resolve each locus as a whole, such as IsoQuant, are built for this case. The spike-in tests therefore show Autoref on unannotated genes, where it gave the most complete but the least precise list. They do not test the variants of annotated genes for which it was designed, which are the ones a cancer study most needs to find.

Who should use Autoref, and when? It is built for direct RNA sequencing studies in which annotated genes carry isoforms or rearrangements that the annotation lacks, as in cancer. Autoref adds the transcripts it finds to the reference, every original annotated record kept, so that the same reads can be quantified against the enhanced reference, and each call carries the verdict of a named rule, so a user can audit any call or relax one rule. Its operating point’s output is identical across runs and thread counts, though our pipeline takes the operating point from its default run, whose re-alignment at 16 threads is not guaranteed deterministic, although no divergence was seen. Its junction calls add fusions between chromosomes and back-splices, which a collinear transcript model cannot express. A study that wants Autoref’s longest list of candidates can take the unfiltered set or the full discovery set, at a cost in precision. Where whole genes are missing from the annotation, as for the spike-ins, an assembler such as IsoQuant gave a cleaner list.

## 5 Limitations

Several limitations remain. Autoref’s rules were tuned on two synthetic collections, and the held-out, mouse and *Arabidopsis* collections on which it was tested were drawn from the same generator’s design. The blind test therefore shows how Autoref performs on new transcripts and new reads of a familiar design, not on a new design, and part of its lead may come from rules fitted to that design (Norel et al. 2011). Under the pre-specified overlap rule, every call credited to a planted transcript counts in precision, and Autoref writes more such calls than the other tools: fragments and near copies of a call it has already made, kept because each call is judged against the annotation alone. With one credited call counted per recovered transcript and re-stating models removed, StringTie2’s F1 exceeded the operating point’s on the held-out, mouse and *Arabidopsis* collections (Appendix E). Removing such satellites against Autoref’s own stronger calls is work for its next release. The tools also read different inputs for fusions: Autoref’s junction calls and the assemblers read the synthetic reads alone, while LINDTIE read them within the whole background run. A post hoc check on the rehearsal collection gave the junction calls the background run too: their fusion counts held, and they hit 1 of 200 near-miss decoys (Appendix B). The check left out the held-out collection and the assemblers. At LRGASP’s SIRV loci most of the operating point’s unmatched calls were satellites of an isoform whose intron chain it had also called, though with every satellite removed its precision there would still be below IsoQuant’s.

Each assembler ran in the benchmark at its release in Table 1, older than the newest when the benchmark was set; the newest (StringTie 3.0.3, FLAIR 3.0.1, IsoQuant 4.1.0, Bambu 3.14.0) ran afterwards on the tuning collections and the mouse and *Arabidopsis* collections alone. Autoref’s constants encode human transcript structure. On the *Arabidopsis* collection the operating point made 21 decoy calls, against 2 on mouse. Under the second scoring, IsoQuant and Bambu at their fixed command lines made 8 and 1 there, and the operating point’s ROC interval on *Arabidopsis* included 0.5. Autoref also needs more memory and time. Our pipeline’s default run took 21.8 to 26.7 GiB per HEK293T sample, against at most 5.2 GiB for an assembler, and release 1.9.3 ran 14,461 and 35,682 s at 122.9 and 208.7 GiB on H1975’s two runs, more than any assembler’s fixed command line there. Direct RNA libraries are built on the poly(A) tail (Workman et al. 2019), so transcripts without one, such as circular RNAs, are largely missed in real samples whatever the method (Amaral et al. 2023); our planted circles test the method, not the chemistry. The analyses we did not run are named in the Methods. The effect of the enhanced annotation on quantification was not tested here, including whether near-duplicate models split reads between them.

## Acknowledgements

The authors most sincerely thank Hélène Zuber and Dominique Gagliardi for stimulating and insightful scientific discussions and donation of their expertise as well as *Arabidopsis* RNA samples. The authors are very grateful to the Biocodecs Group, the RNA Innovation Foundry (RIF), and The Australian Centre for RNA Therapeutics in Cancer (ACRTC) teams for useful and enabling discussions throughout the project. The authors would like to acknowledge their use of the Kaya HPC facility at UWA and the unwavering, highly enabling support provided by the Kaya HPC team, including the amazing contributions and work of Chris Bording. Claude Code (Anthropic) assisted with writing some of the code; the authors directed all work otherwise and take full responsibility for the manuscript.

## Ethics

The mouse tissue behind the mouse collection was collected under the approval of the Garvan Institute/St Vincent’s Hospital Animal Ethics Committee and the University of New South Wales Animal Care and Ethics Committee (Santos-Rodriguez et al. 2026). Work on *Arabidopsis thaliana* plants needs no ethics approval.

## Funding

European Union’s Horizon 2020 Research and Innovation Programme, Marie Skłodowska-Curie grant agreement No. 890462, to A.C.; French Agence Nationale de la Recherche (ANR) grants 21-CE40-0005 and 23-CE45-0030 to A.C.; National Health and Medical Research Council of Australia (NHMRC) Investigator Grant (GNT1175388) to N.E.S.; Bootes Foundation Grant (2022) to N.E.S.; Australian Research Council Discovery Grants (DP180100111, DP250103133) to N.E.S.; CNRS Postes Rouges Grant (2025) to N.E.S. N.E.S.’s salary is supported by a grant of the Cancer Research Trust through the Australian Centre for RNA Therapeutics in Cancer (ACRTC).

## Data availability

Autoref 1.9.4, based on 1.9.3 and giving in its release tests the outputs of the releases run here (1.9.0, and 1.9.3 on H1975’s runs), is available free of charge as executables for Linux, macOS and Windows under the Creative Commons Attribution-NonCommercial-NoDerivatives 4.0 license (CC BY-NC-ND 4.0) at https://github.com/Arnaroo/Autoref. On Windows, the paths that call minimap2 (Li 2018) (the full discovery set’s re-alignment, and so our pipeline’s default) are refused when minimap2 cannot be launched. Whether they run when it can was not tested. Autoref’s source code is not released. A run needs INDEGRA’s allocation and process tables. INDEGRA 1.2.0, which prepared the synthetic collections, is released at https://github.com/Arnaroo/INDEGRA. The builds that prepared the real reads, INDEGRA 1.3.11 and T2GD 1.21.3, or their superseding versions, will be released; T2GD 1.22.0 is released at https://github.com/Arnaroo/T2GD.

The collection generator, the scorer and the run scripts for the benchmark, with the fixed command lines of Autoref’s outputs and of the four assemblers and the recipes of the rehearsal, earlier tuning, mouse and *Arabidopsis* collections, are in the folder `benchmark/` of Autoref’s repository, the code under the MIT license and the data under CC BY 4.0. From a recipe, the generator rebuilds a collection’s files and checks them. The executables run the operating point from a sample’s alignments and INDEGRA’s tables. The benchmark scores each tool’s output on the tuning collections and the mouse and *Arabidopsis* collections under the pre-specified scoring, and runs the four assemblers from their fixed command lines. Autoref’s outputs also need INDEGRA’s products for each collection, which a reader cannot make for the human and *Arabidopsis* collections until their background runs are released. The folder also gives the tables left out of this article: every planted class of the held-out collection against every output with its intervals, H1975’s spike-ins by output and run, the assemblers’ tuning, the mouse and *Arabidopsis* collections by command line and their run time and memory, and each assembler’s newest release. The held-out collection’s reads, seeds and ground truth stay unseen until the peer-reviewed article (Appendix C), and until then a reader cannot recompute its numbers.

The direct RNA reads of the four HEK293T samples of the withheld-reference test, of the HEK293 background run behind the synthetic collections and of the *Arabidopsis* background run are in-house data, to be deposited in the Sequence Read Archive and released upon publication; until then the withheld-reference test cannot be repeated, and a human or *Arabidopsis* collection cannot be mixed into its background run. The mouse background run is public, in BioProject PRJNA1188790 (Santos-Rodriguez et al. 2026). The third-party data are available from ENCODE (LRGASP’s WTC11 and mouse embryonic stem cell direct RNA, ENCSR392BGY and ENCSR369OLY) and LRGASP’s data portal (https://lrgasp.github.io), the European Nucleotide Archive (LongBench’s H1975 direct RNA, SRR30947490 and SRR31770145 in BioProject PRJNA1171488), Ensembl (releases 109 and 114) and Ensembl Plants (release 61). The spike-in tests use these public reads and annotations and the spike-ins’ own sequences and annotations (RNA sequins version 2.4, as distributed in https://github.com/XueyiDong/LongReadRNA, and Lexogen’s SIRV-Set 4, from https://www.lexogen.com/sirvs/download/); the DRS pipeline that prepared them will be released upon peer-reviewed publication.

## Appendices

### Appendix A. The rules and their parameters

Autoref builds, keeps or refuses, and ranks its calls by explicit, deterministic rules, each set by a named constant; no fits or otherwise probabilistic learned decisions are used. The values are those of the release under test, Autoref 1.9.0, at the options of its fixed command lines (Appendix B).

#### The transcript-space path

On the tuning collections, the genome-space path made every call of the operating point (503 on the earlier tuning collection, 2,325 on the rehearsal collection), for the structural reason given in Section 2.2. The unfiltered set’s transcript-space calls (5 on the earlier tuning collection, 15 on the rehearsal collection) were single exons, all refused by the precision filter, and the full discovery set made 10 back-splice calls on the rehearsal collection.

For a collapsed isoform with k supporting reads, n_nc non-canonical junctions, n_snap junctions moved to reach a canonical motif, a single-exon flag s, and the mean fragmentation rate kappa and mean integrity DTI of its transcripts (as INDEGRA estimated them, a missing kappa taken as 0 and a missing DTI as 10), Autoref’s test against noise is:

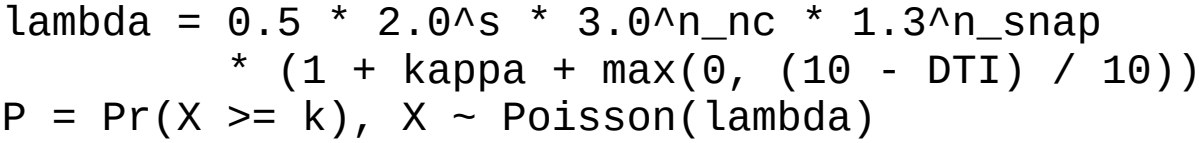

A transcript-space call needs at least 2 mutually overlapping reads, a length of at least 200 nt and a discovery P value of at most 0.05, and FSM and ISM candidates (below) are never written. Autoref also revisits in transcript coordinates the reads INDEGRA reallocated and those it discarded, and calls consensus 5′ and 3′ ends shifted from the annotated ones. A coding-potential score types a call and never keeps, refuses or ranks it.

#### The explicit decision

A candidate whose intron chain equals an annotated transcript’s is a full splice match (FSM), and a contiguous sub-chain of an annotated chain is an incomplete splice match (ISM). A single exon covering a single-exon annotated transcript at a reciprocal overlap of at least 0.95 is also FSM.

A gene on the candidate’s strand counts when one of the candidate’s exon blocks overlaps one of the gene’s exons (the merged exon blocks of its transcripts). With no counted gene, a candidate is genic when it overlaps the span of a gene on its strand, antisense when it overlaps a gene on the other strand only, and intergenic when it overlaps no gene. With two or more counted genes of which exactly one is protein-coding, the candidate is taken as that gene’s. Two adjacent counted genes (neither nested, no gene of the strand between them) make a read-through, and other sets a fusion. With one counted gene, a candidate whose splice sites are all annotated on the strand is novel in catalog (NIC), and one with an unannotated site novel not in catalog (NNC). The catalog of sites is the strand’s, not the counted gene’s, so a candidate using the site of a neighbor whose exons it does not overlap is NIC.

#### Genome-space assembly

| **Rule** | **Parameter (switch)** | **Value** |
|---|---|---|
| a read’s splice site moves to the annotated site of its side, nearest first, a tie to the lower coordinate, never emptying a block or an intron | snap window (--denovo-snap-window) | 2 bp |
| an annotated internal exon skipped by a read’s gap is restored when the bases recovered (those past the annotated sites, counted only where the read’s own site is not annotated, plus insertions within 15 bp of the gap) are at least half the exon, at least 8, and at most twice the exon plus 4; an exon under 8 bp is never restored, and a read at its own annotated site keeps it | largest exon restored (--exon-rescue-max) | 60 bp |
| supplementary alignments are assembly reads, except one overlapping another alignment of its read on its contig and strand, and the supplementary members of a fold-back (two alignments of a read on opposite strands of one contig, half or more of either’s aligned bases on the other’s); a model counts a read with two parts once | --assemble-supplementary | on |
| two reads join one group when they overlap or touch | bridge gap | 0 bp |
| intron ends within this window are one boundary | boundary tolerance | 5 bp |
| an intron is kept when this many reads carry it | boundary support | 2 reads |
| the reads of a group are partitioned by intron chain, one model per chain carried by this many reads | --splice-graph-split, --split-min-reads | on, 2 reads |
| a member read is cut at an intron too few reads support and its longest clean piece (most aligned bases; the lower start on a tie) is kept; unspliced members are grouped by stretch of coverage | --phase-trim | on |
| a model needs this many reads | assembly minimum; explicit minimum (--denovo-min-support) | 2 reads |

For a model built by the chain split from n reads, c = min(1, n / 5), times 0.8 for a single exon, and the intergenic tier’s score starts from it.

The model’s chain goes through the chain test and the categories above, and the model becomes a call only as NIC, NNC, genic, antisense, fusion or read-through. A model that the chain test takes as ISM is NIC when its terminal exon retains a run of its parent’s introns, each spanned by a member read by at least 5 bp on both sides, walked outward from the matched chain and stopped at the first intron without such a read (`--retention-run`, on), and each retained intron is named in the call’s reason. A model that overlaps no gene on either strand is an intergenic call, and the full discovery set filters intergenic models at 2 reads and 200 nt (`--intergenic-tier`, part of `--full-discovery`).

#### The precision filter

The precision filter (`--precision-gate`) sets Autoref’s operating point by reading each call against its best parent, the annotated transcript sharing most exonic bases with it. The internal deficit is the number of parent exonic bases the call misses between the first and the last base the two share. The internal excess is the number of call exonic bases inside the parent’s span (its first exon’s start to its last exon’s end) that are not parent exonic bases. The first row that applies gives the verdict.

#### The precision filter’s verdicts

| **Order** | **The call** | **Verdict (switch, value)** |
|---|---|---|
| 1 | a multi-exon call whose chain is an annotated chain, whole or a contiguous sub-chain, once each of its unannotated splice sites within 10 bp of an annotated site of its side moves onto that site, unless the chain retains an intron a read shows | fail:near_known (--near-known-window, 10 bp) |
| 2 | NIC, NNC, fusion or read-through without a parent | fail:no_parent |
| 3 | NIC, NNC, fusion or read-through whose deficit and excess are both under 20 bp | fail:min_feature (--precision-min-feature, 20 bp); a multi-exon call that reaches it passes |
| 4 | a single-exon antisense call | fail:single_exon_antisense |
| 5 | a single-exon genic, fusion or read-through call inside one annotated exon of its strand, with 10 bp of slack at each end | fail:exon_fragment (--exon-fragment-tol, 10 bp) |
| 6 | a single-exon genic, fusion or read-through call no member read of which spans an annotated intron it covers | fail:single_exon_unspanned |
| 7 | every other call | pass |

Under `--precision-gate=strict` a refused call is removed before the merge into the reference, and under `off` it is kept with its verdict. Autoref writes every genome-space call’s verdict into the discovery table’s last column, `gate`. The minimum of 20 bp was set on the tuning collections, above the splice-site shifts the generator plants in the decoys (1 to 2 bp in the near-miss extended-exon and truncated-exon decoys, 2 to 8 nt in the class splice site wobbled) and the bulk of the junction moves measured there (10 to 19 bp, of 4 to 70 bp in all), and below the planted exon features of MINTIE’s splice classes (30 to 199 bp).

#### The score

Autoref ranks a genome-space call with n supporting reads by this score (for the full discovery set’s intergenic calls, the intergenic tier’s score stands in place of n / (n + 3)):

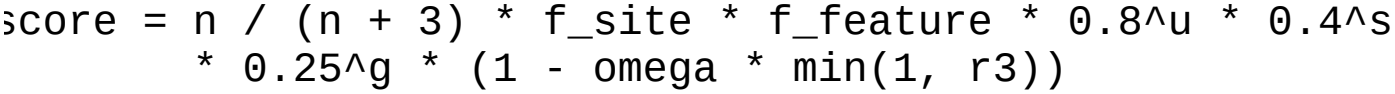

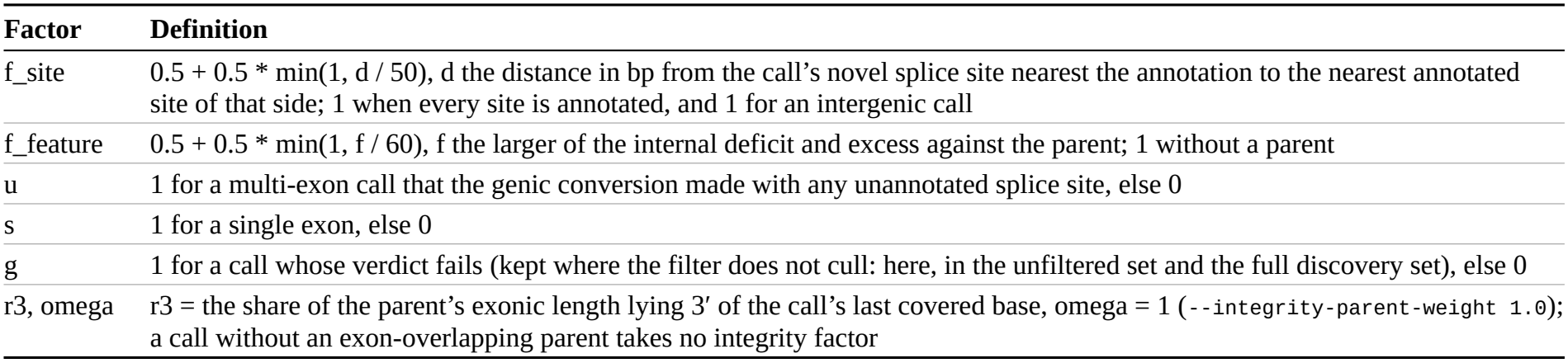

Both f_site and f_feature apply to multi-exon calls (`--novelty-score`, on). Every factor lies in [0, 1], and the product is clamped to [0, 1]. The re-alignment’s own intergenic calls (the full discovery set) keep that path’s score.

#### Junction calls

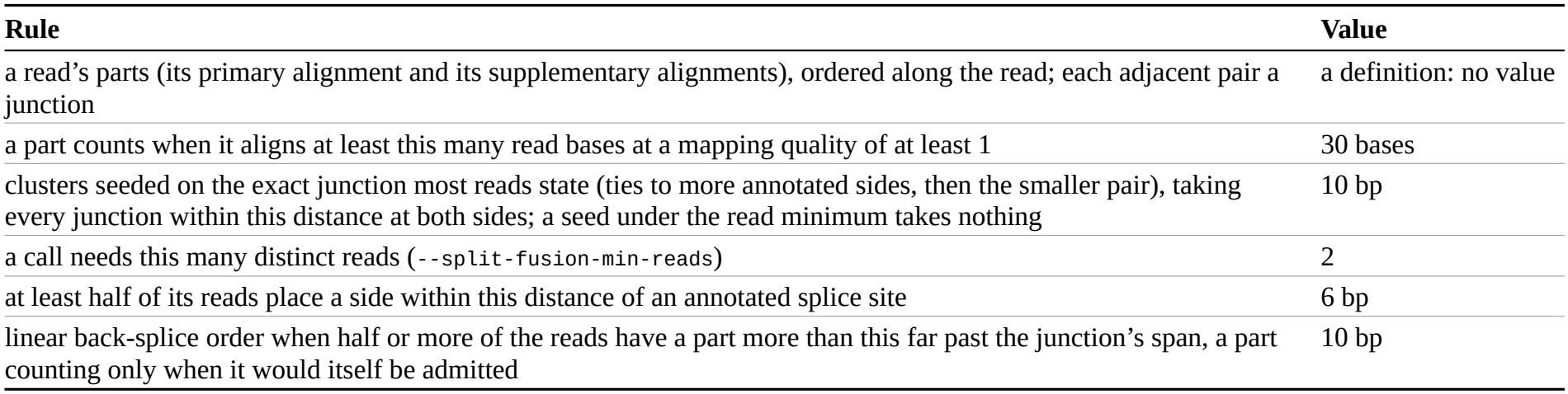

| **Rule** | **Value** |
|---|---|
| a read’s parts (its primary alignment and its supplementary alignments), ordered along the read; each adjacent pair a junction | a definition: no value |
| a part counts when it aligns at least this many read bases at a mapping quality of at least 1 | 30 bases |
| clusters seeded on the exact junction most reads state (ties to more annotated sides, then the smaller pair), taking every junction within this distance at both sides; a seed under the read minimum takes nothing | 10 bp |
| a call needs this many distinct reads (--split-fusion-min-reads) | 2 |
| at least half of its reads place a side within this distance of an annotated splice site | 6 bp |
| linear back-splice order when half or more of the reads have a part more than this far past the junction’s span, a part counting only when it would itself be admitted | 10 bp |

The classes are `split_read` (two genes, or a gene and none), `split_read_inversion` (one gene, opposite strands), and `split_read_backsplice_linear` and `split_read_backsplice` (one gene, one strand, back-splice order, by the linear test above). Two sides of one gene in linear order are set aside. A junction a detector’s row already states, or a back-splice whose junction closes a circle the run states, is counted and not written again. The rows go to `chimeras.tsv`, beside the discovery table, and no discovery’s score or verdict is touched.

#### The full discovery set

The re-alignment runs minimap2 with the permissive preset `-C0 --splice-flank=no -un -k 13 -w 4 -G 500k`, seed 42, at `--permissive-threads` threads (16 in this article; one thread makes it deterministic). Its reads are those that `--permissive-fastq` names, here every read of the collection or the sample.

#### The detectors

| **Detector** | **Rules** |
|---|---|
| back-splice (circles) | a canonical motif at the snapped junction on the alignment’s strand; at least 2 distinct reads cross it (a rolling-circle read counts once); a loop of 100 bp to 1,000,000 bp; the circle’s exon chain is the union of its reads’ aligned blocks, clipped to the snapped span |
| two-locus | a resolved circle whose two ends lie in disjoint annotated gene sets on one contig is diverted to the junction table |
| off-scaffold chimera | a canonical donor and acceptor, each read from its own contig on its own strand; at least 2 distinct reads; an unaligned query gap of at most 2 bp; the lower mapping quality of the two parts at least 1; junctions between a chromosome and one of its own alternative scaffolds, by the NCBI assembly report’s lineage, set aside |
| pre-mRNA tag | a call matching a multi-exon parent (greatest exon overlap) that retains every intron of it with none spliced |
| splice-intermediate tag | a call matching a multi-exon parent that spans its whole intron chain and retains a strict, non-empty subset of its introns; disjoint from the pre-mRNA tag |

### Appendix B. Autoref’s outputs and the tools as run

#### Autoref’s outputs

Each output of Autoref that the benchmark scored ran the same binary from one fixed command line. Common to every output:

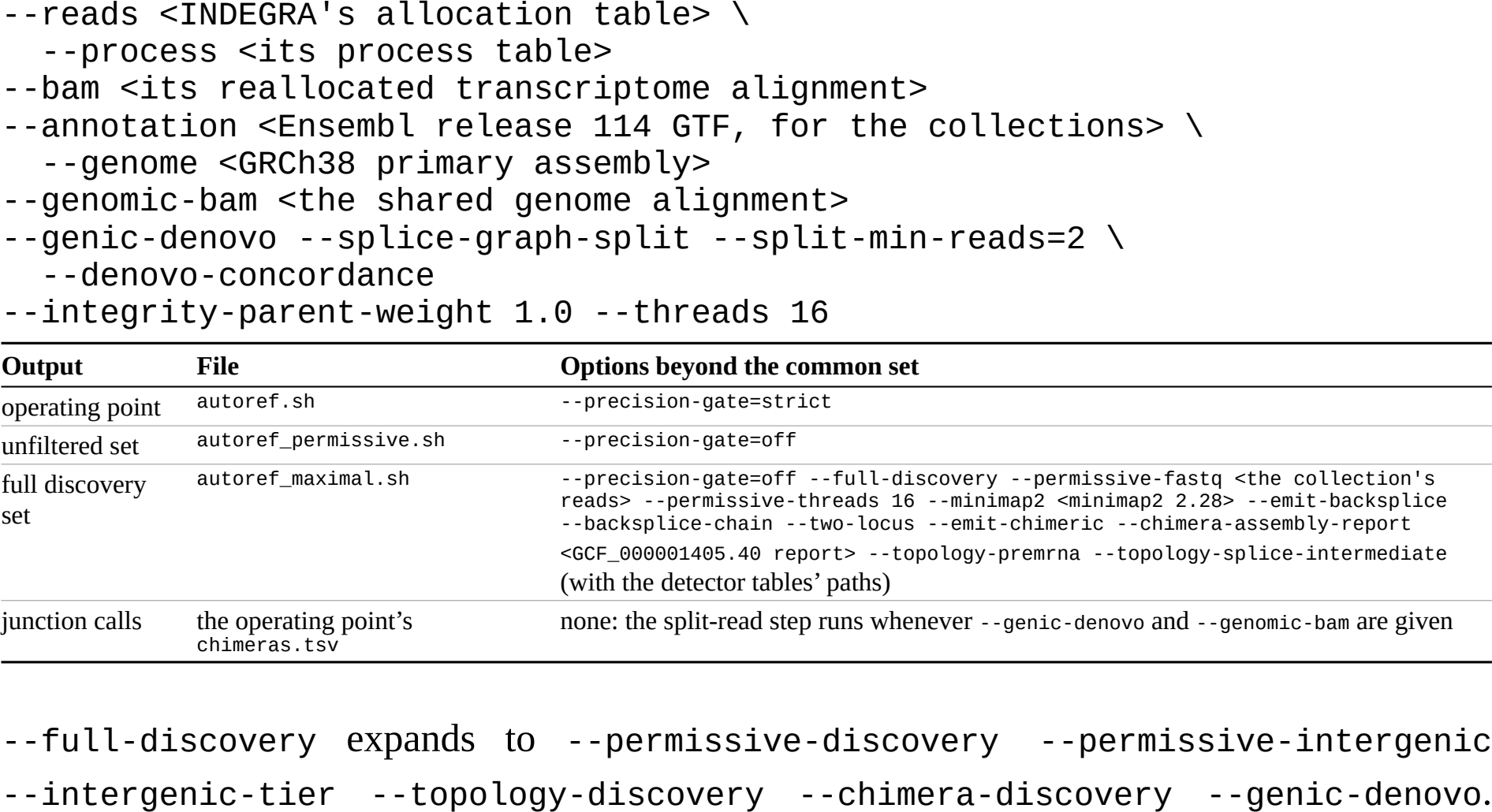

On real data, our DRS pipeline’s default passes the same paths as separate flags, without --intergenic-tier and with an explicit --original-bam (Appendix F).

#### Releases and determinism

Release 1.9.0 was used to run every analysis of this article, the synthetic collections, TS9 and the other tools’ own data, in its x86-64-v3 build, and each output checked that build’s digest before it ran. H1975’s two runs used release 1.9.3, a patch that computes the genome-space assembly’s retention census in near-linear time with the same defaults, flags, columns and decisions. Release 1.9.0 could not finish within its time limit. The builds of 1.9.0 and 1.9.3 that ran the analyses are not deposited.

Release 1.9.4 is distributed (Data availability) and is based on 1.9.3 with the messages, help and license line changed.

Autoref is fully deterministic except just one step. Parallel work is split by locus and merged in a fixed order, every table is written in one total order, and in the release checks of 1.9.0 each of the three builds gave identical outputs (602 files) across runs, thread counts of 1, 2, 4 and 8, and input orders. The one exception is the full discovery set’s re-alignment, which minimap2 makes deterministic only on one thread (`--permissive-threads`), and is not Autoref’s limitation as such.

#### The other tools tested

Each of the other tools ran at the release named in Table 1, the four assemblers from Bioconda (Grüning et al. 2018) and LINDTIE at its tag v0.2.2, with its shipped parameters and its published references (Tan 2026). When the benchmark was fixed on 7 November 2026, each of the four assemblers had a newer release, none of which was run in the benchmark, while LINDTIE ran at its newest tag. The newest releases of the four assemblers were run afterwards, at the same fixed and tuned command lines, on the two tuning collections and the mouse and *Arabidopsis* collections. JAFFAL (Davidson et al. 2022), a long-read fusion caller, was left out, as pre-specified: it had never run on the rehearsal collection, and a first run on the held-out collection could not be told apart from a result.

#### The command lines

Each assembler ran from one fixed command line:

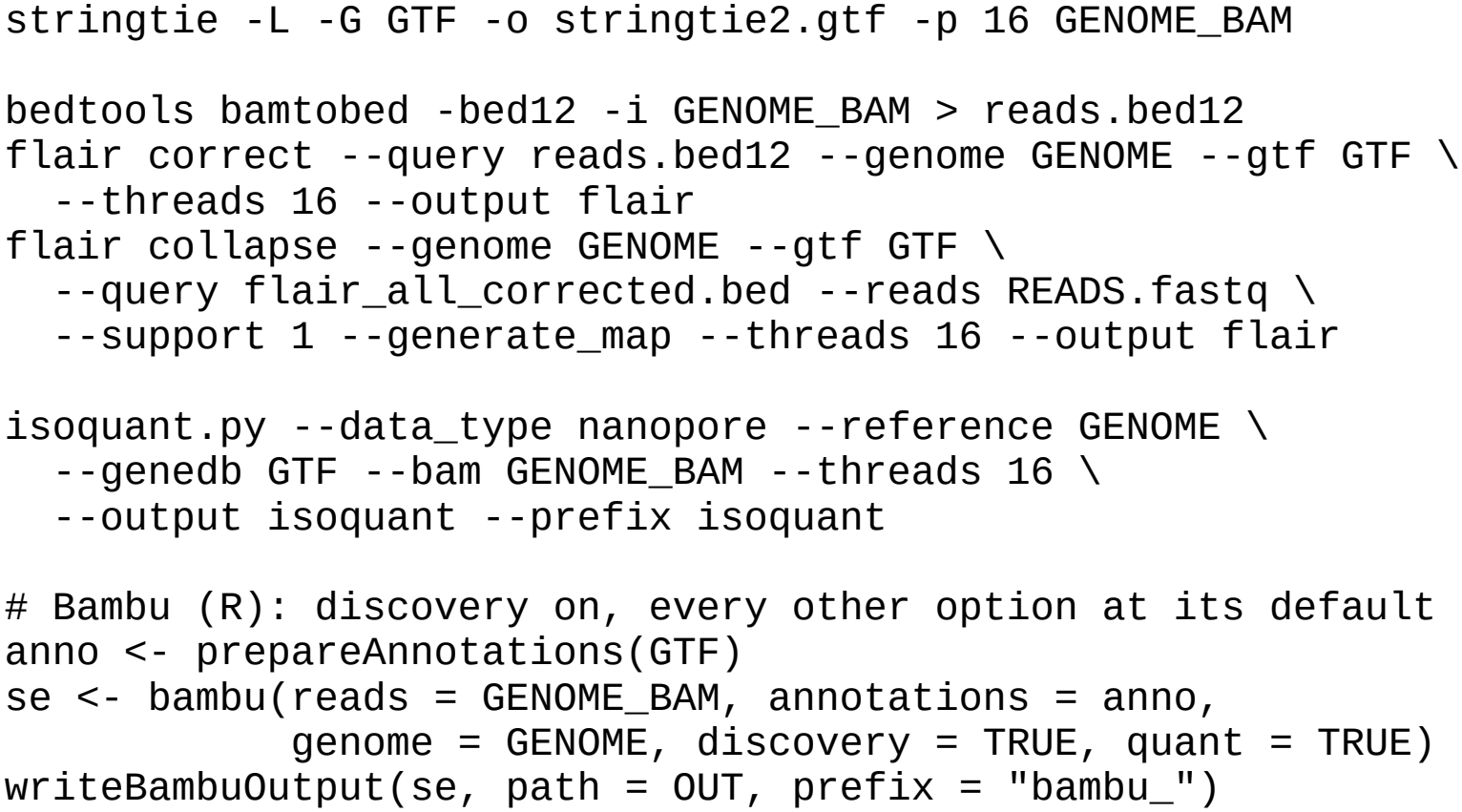

The same lines ran, with only their inputs changed, on the tuning collections, the held-out collection, the mouse and *Arabidopsis* collections and every real dataset the assemblers read here (TS9, H1975 and LRGASP’s data), with the inputs below (Appendix F).

#### The assemblers’ inputs

| **Input** | **What it is** |
|---|---|
| GENOME_BAM | on the human synthetic collections, the shared genome alignment |
| GTF | on the human synthetic collections, the Ensembl release 114 annotation; on the mouse and *Arabidopsis* collections, each collection’s own annotation (the mouse collection’s Ensembl release 114, the *Arabidopsis* collection’s Ensembl Plants release 61); on real data, each dataset’s guide |
| GENOME | on the human synthetic collections, the GRCh38 primary assembly; on the mouse and *Arabidopsis* collections, each collection’s own genome (the mouse collection’s GRCm39, the *Arabidopsis* collection’s TAIR10) |
| READS.fastq | on the human synthetic collections, the collection’s synthetic reads |

FLAIR’s `--generate_map` writes the isoform-to-read map from which each isoform’s read count is attached, and it changes no model. Bambu trained a classifier on the sample’s own annotated read classes and set its novel discovery rate from the data, recommending and using 0.238 for a baseline false discovery rate of 0.1.

No output was filtered beyond what the scoring rules themselves leave out on the benchmark: the calls that the novel view drops (Appendix E) and the models that the known-model filter removes (Appendix D). The two rules applied to the real data are given in Appendix F.

#### The score each tool ranks by, and its view

To judge whether a tool ranks real calls above decoys, we took the score by which it ranks its own calls, in its pre-specified view.

#### Each tool’s ranking score and view

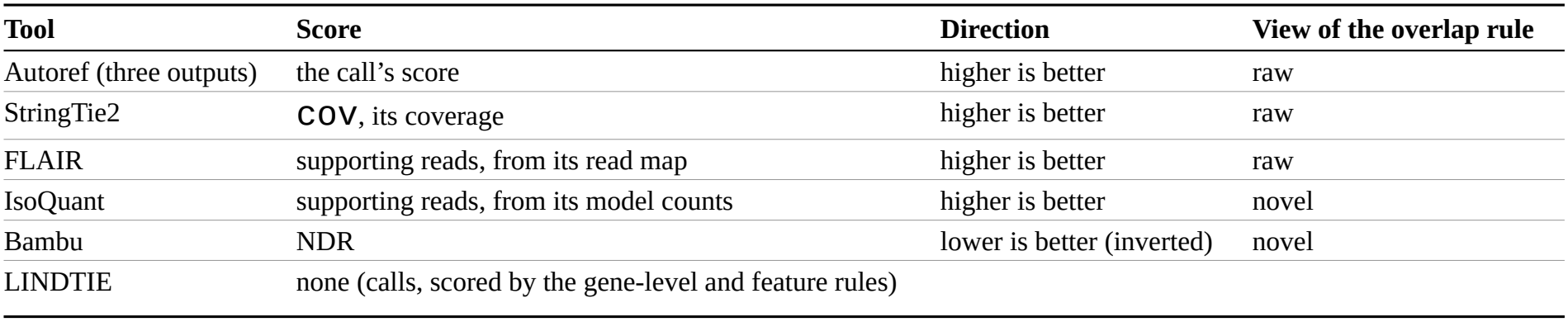

#### LINDTIE’s two designs

LINDTIE ran in two designs, each as one job on 48 CPUs. In design B, the case was the held-out collection’s 223,201 synthetic reads within the whole background run, 6,319,171 reads. Its control was the 2,100 wild-type twins at 100 molecules each, 214,454 synthetic reads within the same background, 6,310,424 reads, built with seeds of its own. The single-sample design ran the case alone. On the rehearsal collection, design B’s gene-level hits ranged over 356 to 386 of 1,500 across draws, with no decoy hit, a spread that belongs to the rehearsal and stands beside the one draw on the held-out collection.

#### The junction calls with the background run

After the benchmark, we repeated Autoref’s junction calls on the rehearsal collection with the background run in their input, so that they read the reads LINDTIE’s design B read. The background run’s 6,095,970 reads were aligned to the genome with the aligner and options of the synthetic reads’ alignment and merged with it, 6,318,080 reads in all. Autoref 1.9.0’s operating point ran unchanged on that alignment with the same transcriptome tables, since INDEGRA’s input already held the background, and the calls were scored by the same rules. Run again without the background, the operating point reproduced its earlier output exactly.

With the background, Autoref made 798 junction calls against 640. All 640 calls made without it were made again, with the same ends and read counts, and 73 of the 158 new calls had neither end in any planted transcript. On the seven classes the junction calls are scored on, the counts did not change under either rule. On the three pre-specified fusion classes they recovered 65, 78 and 83 of 100 at gene level and 64, 76 and 82 with both ends within 10 bp, against design B’s 28, 32 and 40 in one draw and 24, 35 and 41 in the other at gene level, and each 95% Wilson interval stayed above those of LINDTIE’s two draws under both rules. The circles whose reads wrap and the two-chromosome fusions recovered were also unchanged (23 of 40 and 14 of 40). The new calls hit 1 of 200 near-miss decoys at gene level and none with both ends within 10 bp, against 0 of 200 without the background and 0 and 0 of 200 for design B’s draws. They also hit 3 of 800 planted transcripts of the classes the junction calls do not target, against 0 of 800. The run took 117 minutes at 27.4 GB, against 2 minutes at 15.3 GB without the background. Its transcript models recovered 878 of 2,160 planted transcripts against 797 of 2,160. Their precision cannot be measured here, because the collection’s record of what was planted does not include the background run’s own transcripts. The check did not use the held-out collection or rerun the assemblers with the background.

### Appendix C. The synthetic collections and their classes

#### The generator

The generator runs in four stages, each seeded:

1. **Planting** (`gen_transcripts.py`). Transcripts are planted on the GRCh38 primary assembly with the Ensembl release 114 annotation and written as `truth_transcripts.fasta`, `truth.gff3` and `labels.tsv`. The mouse decoys are drawn from the GRCm39 primary assembly and screened against GRCh38 with minimap2: three times the windows needed are drawn, and the first that do not align at 80% identity or more are kept.
2. **Molecules** (`drs_fragment.py`). Each transcript’s molecules are drawn at its target coverage (2, 3, 5, 8, 12, 20, 30 or 50; 80, 150 or 300 for one in three of the degradation decoys drawn 5′-short and two in three of those drawn 3′-short; 50 for MINTIE’s classes and their twins). Each molecule is a 3′-anchored fragment whose 5′ start is drawn from a decaying distribution, and the 3′-truncation decoys use 5′-anchored fragments with a sharp or a tapering 3′ boundary.
3. **Errors** (`apply_badread.sh`). Badread 0.4.1 adds nanopore errors and emits every fragment whole as one read:

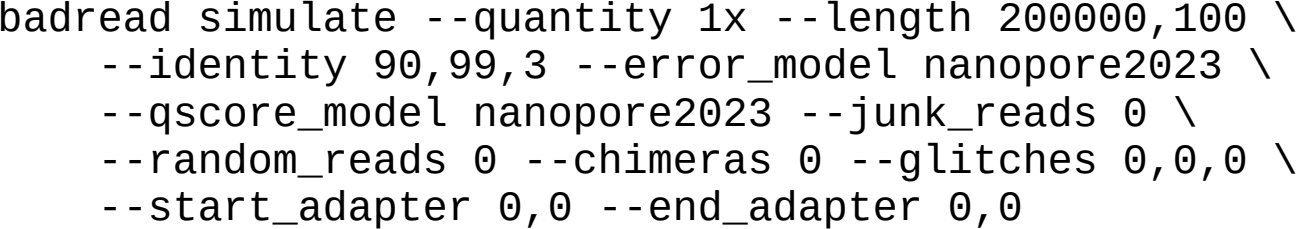
4. **Orientation** (`orient_reads.py`). Each read is restored to its sense strand, undoing Badread’s random orientation.

#### The mix with a real run

To give Autoref and INDEGRA the inputs of a real run, each collection’s synthetic reads were mixed into the background run. For the rehearsal and held-out collections, the background run’s reads were realigned with minimap2 2.28 to Ensembl release 114’s cDNA and non-coding RNA sequences, the synthetic reads were aligned to the same sequences, the two alignments were merged, and INDEGRA 1.2.0 allocated the reads. The synthetic reads alone were aligned once to the GRCh38 primary assembly, and this genome alignment, which contains every synthetic read, is the one that Autoref’s genome-space assembly, its junction calls and the other tools read. The earlier tuning collection was mixed by the same steps into the background run as first aligned against Ensembl release 109’s cDNA, without non-coding RNA, and allocated by INDEGRA 1.2.0. Only Autoref’s transcript-space path reads INDEGRA’s allocation.

#### The classes

The planted classes are listed with their counts in Table A1. The decoy class “splice site wobbled” carries 59 decoys, the 59 its builder produced of the 60 asked. MINTIE’s classes were planted under MINTIE’s rules, as re-implemented here.

#### MINTIE’s rules as re-implemented

| **Rule** | **As re-implemented** |
|---|---|
| eligible genes | through a transcript of three or more exons, and overlapping no other gene on either strand |
| variants | one variant per gene, and genes drawn without replacement across the classes |
| the transcript | the alphabetically first eligible transcript |
| indels | 7 to 49 bp, at least 10 bp inside their exon |
| blocks | 30 to 199 bp |
| fusions | the 5′ partner’s first two exons and the 3′ partner’s last two |

The re-implementation departs from MINTIE’s simulator in four ways (Cmero et al. 2021). Partial tandem duplications and inversions take 1 to 3 exons, as MINTIE’s parameter file says, where its code draws 1 or 2. A novel exon is moved to the nearest position with canonical AG and GT flanks. Every class is drawn on both strands, and the wild-type twins are planted at the variant’s depth.

#### Seeds and blinding

The tuning collections’ seeds (1031, 2031 and 3031 for the earlier tuning collection’s generator, molecules and errors, and 1547, 2547 and 3547 for the rehearsal collection’s) and their recipes are in the benchmark, whose generator rebuilds and checks their files (Data availability). The held-out collection’s reads, seeds and ground truth stay unseen until the peer-reviewed article.

#### Disclosures

On 7 November 2026, after its plan was signed, the held-out collection was set: its files were made read-only under a record of their digests, and the run scripts could read them only with a token. On 6 November, before the collection was set, a copy of it, ground truth included, was written to the team’s working kit, where members of the team could read it. The blind scoring read the original, and the access times cannot show whether anyone opened the copy. The collection’s label table, and that of a failed first build sharing 226 of its 4,879 rows, were in the project’s synced tree from 5 November and in the kit from 6 November. From 5 November at 12:00 until the collection was set, no AI session’s transcript on the development machine names either file in a call or prints a line of it with its path (318 transcripts scanned); this does not cover other machines or accounts, people reading the tree or a copy of the kit, or a script walking the tree. N.E.S. decided on 8 November 2026 to keep both copies. After the blind run, the scoring’s joins, the seven outputs’ prediction files and the collection’s labels were read by explicit path for two counts that no pre-specified test reads and that are not reported here.

### Appendix D. The scoring rules and the statistics

#### The scorer

One scorer, the same code for every tool, scored every output. The md5s pin the files of record; the benchmark ships copies stripped of comments and of unused modes, `truth_join.py` as `overlap_join.py`, whose md5s differ and whose scores on the tuning collections equal the record’s.

#### The scorer’s files

| **File** | **md5 (pinned before the blind run)** | **Role** |
|---|---|---|
| truth_join.py | 573d76e5c49783ef979f3ba996512270 | the overlap rule’s join |
| score.py | a4c6f3dfa549f092e7bb7618fded4d91 | precision, recall, F1, per-class recovery, the cut at a declared false fraction |
| auc.py | e7206fa131a608fc230d07a8b0620b7a | ROC and precision-recall areas with bootstrap intervals |
| novel_view.py | 5efac367d70252fbe84e5f4ce40fc538 | the novel view |
| score_sweep.py | bba91617e90cc2333cf08e51d38d9e62 | the gene-level and feature rules, the known-model filter, the calls mode |
| autoref_chimeras_to_calls.py | 411a60a3a108c3e7f398309438cf16b3 | the junction calls into the calls format |

Its options: --min-overlap 0.30, --fdr 0.05, --boot 10000 --seed 20260815 --max-predictions 50000, --variant-tol 10, and the Ensembl release 114 GTF as --known-gtf.

#### The overlap rule

The overlap rule gives the benchmark’s tool-level measures. Each call is joined to the planted transcripts on its chromosome and a compatible strand. A planted transcript is eligible when its exonic overlap with the call is at least 0.30 of the call’s exonic length. The call is credited to the eligible transcript with the highest Jaccard index (overlap over the union of the two exonic lengths, compared exactly in integers), an exact tie going to a wild-type twin and any other tie to the planted transcript listed first. A call credited to a twin, to no transcript or to a decoy is not a true call.

Recall’s denominator counts every planted transcript of a real class, whether or not a read was drawn for it: 2,160 on the held-out collection, where the pre-specified plan counted only those with a read.

#### The gene-level rule and the known-model filter

Under the gene-level rule, as in MINTIE’s own evaluation (Cmero et al. 2021), a call hits a planted variant when it lies on the planted gene’s chromosome and its span overlaps the gene’s span, either partner’s for a fusion and the block’s for an unpartnered fusion. Before a transcript-model tool is scored, every model that only re-states the Ensembl release 114 annotation is removed: a multi-exon model whose intron chain equals, or is a contiguous run of, an annotated chain on its contig and strand, and whose terminal exons, where they reach beyond that transcript’s exons, cover no whole annotated intron of any transcript, and a single-exon model inside one annotated exon. The tools’ own labels of known and novel are not used. In a calls table (Autoref’s junction calls, LINDTIE), every call counts, and a call hits when either end lies in the planted locus. A decoy is hit by the same rule, from the negative side.

#### The feature rule

##### The feature rule for transcript models, by variant type

| **Variant type** | **A transcript model hits it with** |
|---|---|
| a deletion | a chain gap at the deleted interval with both ends within 10 bp |
| an extended or a novel exon | a chain exon overlapping at least half of it |
| a retained intron | a chain exon covering the intron to within 10 bp at both ends |
| a truncated exon, an unannotated junction or a fusion on one contig | a chain junction at the planted breakpoint with both sites within 10 bp |
| a fusion with an extended or a novel exon | both the feature and the junction |
| insertions, internal and partial tandem duplications, inversions, a fusion’s inserted bases and fusions between contigs | not applicable to an exon chain |

Recall under the feature rule is taken over the planted transcripts to which it applies. For a calls table, the call’s two ends match one of the event’s breakpoint pairs within 10 bp, in either order, and the rule applies to every planted transcript. For the near-miss extended-exon and truncated-exon decoys, an exon extended or a junction moved by 1 to 2 bp, a hit needs a call junction within 10 bp of the planted junction and nearer to it than to the native junction, by the sum of the distances at its two ends.

#### Which rule carries which claim

##### The rule of each claim, as pre-specified

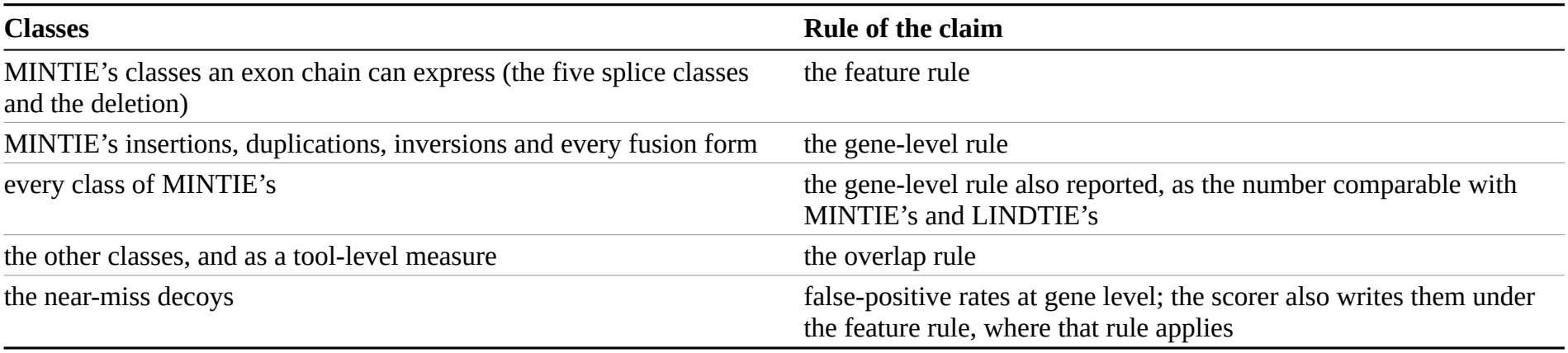

| **Classes** | **Rule of the claim** |
|---|---|
| MINTIE’s classes an exon chain can express (the five splice classes and the deletion) | the feature rule |
| MINTIE’s insertions, duplications, inversions and every fusion form | the gene-level rule |
| every class of MINTIE’s | the gene-level rule also reported, as the number comparable with MINTIE’s and LINDTIE’s |
| the other classes, and as a tool-level measure | the overlap rule |
| the near-miss decoys | false-positive rates at gene level; the scorer also writes them under the feature rule, where that rule applies |

The overlap rule carries no per-class claim on MINTIE’s classes, because it credits no planted insertion, duplication or inversion to any tool, their chains being their twins’, and it over-credits the subtractive classes.

#### Statistics

To ask whether an output ranks real calls above decoys, the ROC area of a contrast is the Mann-Whitney U statistic of the positive against the negative calls’ ranking scores, divided by the product of their numbers, a tie counting one half. The precision-recall area is the average precision, computed over blocks of tied scores.

The positive and the negative calls are resampled independently with replacement, 10,000 times with seed 20260815, and the 2.5th and 97.5th percentiles of the resampled areas give the 95% interval. An output is refused, and reported by its status rather than by a number, when it has no ranking score, a constant score, no positive or no negative call in the contrast, no call at all, or more than 50,000 calls in the view.

Each interval given for a precision, recall, per-class recovery or false-positive rate is the 95% Wilson score interval (Wilson 1927), with z = 1.959964, and on the held-out collection it is computed from the counts of the one scoring, reading nothing of the collection again. F1 is not a proportion and is given without an interval.

Rehearsed from a cold start on the rehearsal collection, the blind job reproduced every point estimate, count and interval exactly across runs for every output, except StringTie2’s intervals, which agreed to three decimals because StringTie2 numbers its isoforms differently from run to run while its models, estimates and counts were identical. Re-run, the scoring job itself reproduced its tables exactly.

### Appendix E. The F1 bounded without annotation re-stating

To compare the tools on what they discover, and not on what they re-state, we bounded the F1 of each tool and each Autoref output under the overlap rule, in the pre-specified view, with every model that only re-states the annotation (a re-stating model) removed. The novel view keeps such a model when it carries an identifier of the tool’s own (every StringTie2 model and on the held-out collection at least 1,219 of FLAIR’s models; Table A2). The known-model filter of each scoring (Appendix D) finds these models by their exons, whatever their identifier: a model with an annotated intron chain, a contiguous run of one, or a single exon inside an annotated exon.

#### The derivation

Under the overlap rule a call is credited to one planted row at most, and a row is recovered when a call is credited to it. A scoring’s tables give n calls, of which t are credited to a real planted row and u are unmatched, the r0 real rows recovered and the D decoy rows called. Per class, they also give the rows that only the calls the filter removes support (the column R1kn of the per-class table), a of the real rows and b of the decoy ones. The filter keeps K of the calls, so k = n - K are removed. The true calls kept, T, are at least r, since each row still recovered keeps a credited call and no call is credited to two rows, and at least t - k. T is at most t - a, since each of the a rows lost at least one true call, and at most K - d - N, since at least d of the kept calls are decoy calls and at least N are unmatched:

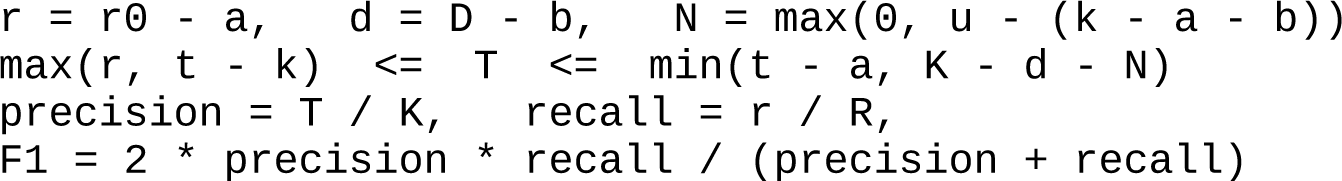

Here R is the 2,160 real planted rows of the held-out collection. The F1 is bounded by its values at the two ends of T, each computed from the counts and rounded once, half up, to three decimals. In the columns of rows recovered and called, “to” joins the count as scored and the count without the removed calls. In the last column it joins the two ends of the F1, given as one value where they round alike.

#### The held-out collection

| **Tool or output** | **View** | **Calls** | **Re-stating models removed** | **Kept** | **Real rows recovered** | **Decoy rows called** | **F1 without the removed, bounded** |
|---|---|---|---|---|---|---|---|
| Autoref 1.9.0, operating point | raw | 2,508 | 10 | 2,498 | 850 to 845 | 8 to 6 | 0.511 |
| Autoref 1.9.0, unfiltered set | raw | 5,862 | 1,201 | 4,661 | 1,276 to 1,155 | 196 to 108 | 0.379 to 0.530 |
| Autoref 1.9.0, full discovery set | raw | 5,853 | 1,202 | 4,651 | 1,280 to 1,159 | 196 to 108 | 0.385 to 0.535 |
| StringTie2 2.2.3 | raw | 4,174 | 2,913 | 1,261 | 985 to 742 | 211 to 8 | 0.434 to 0.460 |
| FLAIR 2.0.0 | raw | 3,989 | 3,135 | 854 | 703 to 413 | 228 to 17 | 0.274 to 0.296 |
| IsoQuant 3.6.2 | novel | 507 | 80 | 427 | 395 to 355 | 8 to 1 | 0.274 to 0.275 |
| Bambu 3.12.1 | novel | 474 | 0 | 474 | 285 | 0 | 0.224 |

The bound was computed after the blind run from that scoring’s aggregate tables: nothing was scored again, and no file of the collection was read for it. The bound is post hoc: only the two views were pre-specified, and this third view was chosen after the tables had been seen. For IsoQuant and Bambu, whose pre-specified view is the novel one, K is the filter’s count over the whole model set. This assumes that the filter keeps no model named after an annotated transcript. The counts agree with it (IsoQuant: 2,385 so named, 2,465 removed; Bambu: 387,954 and 387,954), and only the per-call files could show it.

#### The mouse and *Arabidopsis* collections

The same derivation bounds every line on the mouse and *Arabidopsis* collections (Appendix F), from each one’s pre-specified scoring, over the collection’s 2,160 real rows. There the pre-specified novel view does not remove anything, and the second scoring’s echoes are among the models the filter removes, so the bound is one under both scorings. The operating point’s F1 bounded this way was 0.493 on mouse and 0.537 to 0.538 on *Arabidopsis*, and every line’s bound is given with the benchmark (Data availability). These bounds, too, were made after both collections had been scored, without touching the held-out collection, and for IsoQuant and Bambu they rest on the same premise.

#### One credited call per recovered transcript

The pre-specified overlap rule counts every call credited to a real planted transcript in precision, so several calls on one planted transcript all count. To see how much that favours a tool that writes several calls per transcript, we also counted one credited call per recovered transcript, after the blind run. With n calls, r real planted transcripts recovered and R real planted transcripts in all, precision is then r / n and

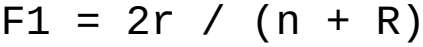

computed from the counts and rounded once, half up, to three decimals. The second view also removes re-stating models. Neither view changes a score of the blind run or a pre-specified view.

The held-out collection’s values are given in the Results (Section 3.1).

#### The mouse and *Arabidopsis* collections

| **Tool or output** | **Mouse, one call per transcript** | **Mouse, re-stating models also removed** | ***Arabidopsis*, one call per transcript** | ***Arabidopsis*, re-stating models also removed** |
|---|---|---|---|---|
| Autoref 1.9.0, operating point | 0.353 | 0.351 | 0.365 | 0.363 |
| Autoref 1.9.0, unfiltered set | 0.316 | 0.333 | 0.335 | 0.352 |
| Autoref 1.9.0, full discovery set | 0.315 | 0.331 | 0.336 | 0.355 |
| StringTie2 2.2.3, fixed line | 0.298 | 0.427 | 0.342 | 0.480 |
| StringTie2 2.2.3, tuned line | 0.296 | 0.427 | 0.343 | 0.483 |
| FLAIR 2.0.0, fixed line | 0.210 | 0.265 | 0.236 | 0.307 |
| FLAIR 2.0.0, tuned line | 0.217 | 0.265 | 0.244 | 0.305 |
| IsoQuant 3.6.2, fixed line | 0.177 | 0.270 | 0.237 | 0.369 |
| IsoQuant 3.6.2, tuned line | 0.246 | 0.348 | 0.284 | 0.392 |
| Bambu 3.12.1, fixed line | 0.006 | 0.227 | 0.026 | 0.298 |
| Bambu 3.12.1, tuned line | 0.009 | 0.304 | 0.044 | 0.367 |

As scored with one call per transcript, the operating point’s F1 stays the highest on all three collections. With re-stating models also removed, StringTie2’s is higher on all three, and on the *Arabidopsis* collection IsoQuant’s at both its command lines and the tuned Bambu’s are too.

Which calls fall on one planted transcript would need the scoring’s per-call joins, which carry the held-out collection’s truth, but these were not seen here. Calls on one chromosome and strand that share an exonic base form a group; in each group the call with the most supporting reads leads, and every other call is classed against it in the classes of the satellites at LRGASP’s SIRV loci (Appendix F). Of the operating point’s 2,508 calls on the held-out collection, 1,961 lie in 579 groups of two or more.

#### Operating point writing several calls per transcript

| **Against the group’s lead** | **Calls** |
|---|---|
| a 3′ fragment of its intron chain | 439 |
| another contiguous part of its chain | 25 |
| a single exon beside it | 118 |
| splice sites 1 to 5 nt off | 30 |
| splice sites 6 to 20 nt off | 129 |
| another intron chain | 641 |

A group is a locus of Autoref’s calls: the generator plants a variant beside its wild-type twin, and both may draw a call, so “another intron chain” also holds distinct planted transcripts. The 741 calls of the first five rows are satellites, as at the SIRV loci. Autoref judges each call against the annotation alone, not against its own stronger calls.

### Appendix F. Real reads, spike-ins and the mouse and *Arabidopsis* collections

#### The withheld-reference test (TS9)

Four HEK293T direct RNA samples were sequenced (SQK-RNA004 kit and FLO-MIN004RA flow cells, sampled at 4 kHz), two from each of the heavy (HP) and light (LP) polysome fractions, each on its own flow cell, one LP and one HP sample (cell culture replicates; in-house data released upon publication). The reads were basecalled with Dorado (https://github.com/nanoporetech/dorado) version 1.4.0, model rna004_130bps_sup@v5.0.0, with its m6A and pseudouridine models and poly(A) estimation, as each file’s header records, and entered our DRS pipeline (version 0.92.0) as unaligned basecalls. The pipeline aligned them with minimap2 (version 2.30) to the withheld transcriptome and to the genome, ran INDEGRA (version 1.3.11) and then Autoref at the pipeline’s default.

The transcripts were ranked by INDEGRA 1.2.0’s final-round read counts, summed over the four samples. The first 200 with coordinates in the annotation, 10 of them single-exon, were removed from Ensembl release 109’s cDNA sequences and from every row of the annotation that names them, gene rows kept. Higher-ranked transcripts on alternative contigs were skipped.

#### Autoref’s flags at the pipeline’s default, one discovery node per sample

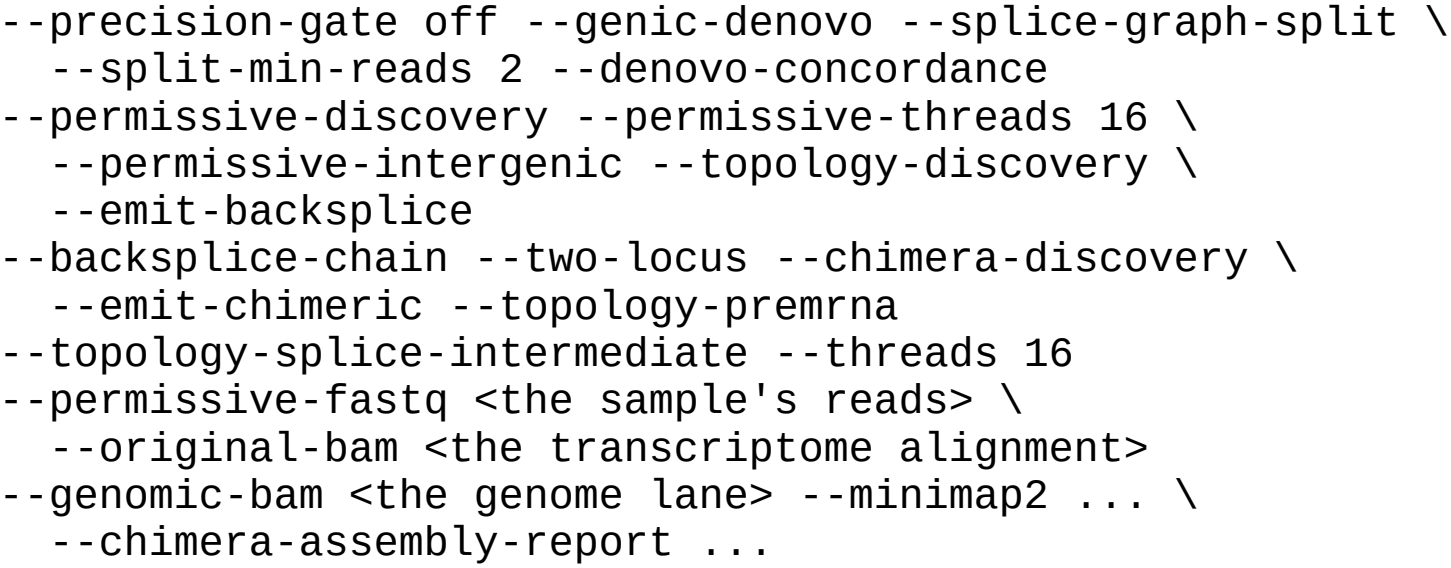

These flags differ from the benchmark’s full discovery set in two ways: they do not pass the intergenic minimum, and they pass an explicit `--original-bam`, whose effect on calls was not measured. On the rehearsal collection, matched by chromosome, strand and exon chain, the full discovery set’s 2,297 calls at “pass” share 2,237 with the operating point’s 2,325, and the operating point’s other 88 are intergenic models under 200 nt, which the minimum removes. By these counts, the default run’s calls at “pass”, made without the minimum, are taken to contain the operating point’s calls and to add those of the re-alignment and the back-splice detector.

StringTie2, FLAIR, IsoQuant and Bambu ran their fixed command lines, with the withheld guide, on the genome-lane alignments of the same samples made in an earlier run of the pipeline (its version 0.90.0, with Autoref 1.8.1), and FLAIR also read the samples’ reads. In all four samples those alignments contain the same records, in the same order, as the ones Autoref 1.9.0 read, and the files differ only in minimap2’s @PG header line.

We classed each miss of the operating point among the 167 withheld transcripts whose chain the annotation lacks, per sample, and an independent recount agreed on every row. A miss is *refused* when the default run’s call carries the exact chain and its verdict is a failure (25 to 31 per sample, 19 to 25 of them by the 20 bp minimum), and *missed with the filter off* otherwise (29 to 47). Among the latter, a *3′ fragment* is a call whose intron chain is a contiguous run of the transcript’s ending at its 3′ end, or a single exon at its 3′ end: 10 to 18 per sample when the fragment may run up to 19 bp into the intron, and 8 to 14 when it may not enter the intron. The distance of a withheld transcript to its closest remaining isoform sums every base by which the two differ, so it approximates, and does not reproduce, the filter’s test of a single feature. The near-identical group of the main text, 1 to 19 bases, leaves out 5 transcripts at 0 bases by this measure, and its percentages are summed over the four samples (152 sample pairs). The analysis is exploratory: no prediction was set before it.

#### H1975’s spike-ins

LongBench’s H1975 lung adenocarcinoma cells (You et al. 2026) gave two direct RNA runs, the second a top-up.

The reference is Ensembl release 109’s annotation (`Homo_sapiens.GRCh38.109.gtf`) and a genome of the GRCh38 primary assembly and LongBench’s 115 spike-in contigs (the sequins’ chrIS, SIRV1 to SIRV7, long SIRVs and ERCCs), none of which the annotation covers. The ground truth is LongBench’s own spike-ins: RNA sequins version 2.4 on chrIS (160 transcripts, 152 of them multi-exon) and Lexogen’s SIRV-Set 4 under its complete (C) annotation of 7 May 2021 on SIRV1 to SIRV7 (69 isoforms, 61 multi-exon). The long SIRVs and the ERCCs are single-exon: their contigs are counted, not scored. H1975’s own transcripts have no ground truth here, and nothing is claimed about them.

The reads ran through our pipeline’s version 0.94.1 with Autoref 1.9.3 (its x86-64-v3 build, Appendix B), INDEGRA 1.3.11, T2GD 1.21.3 and minimap2 2.30, with Autoref’s flags at the pipeline’s default as for TS9. INDEGRA’s second pass, on the enhanced annotation, exceeded the job’s memory on the second run, so the modules after it did not run there. No number of this article rests on the second pass or on those modules. Every row Autoref wrote on the spike-in contigs passes the precision filter (313 and 854), so there the pipeline’s default and the operating point are the same set.

StringTie2 2.2.3, FLAIR 2.0.0, IsoQuant 3.6.2 and Bambu 3.12.1 ran with the annotation Autoref was given, in two families. At their fixed lines they read the genome alignment that each Autoref discovery node read, and FLAIR also read the run’s reads. At their authors’ parameters FLAIR, IsoQuant and Bambu read a second genome alignment of the same reads, made by the pipeline’s minimap2 command with the annotation’s junctions added (`--junc-bed`, one BED12 row for each of the annotation’s transcripts, written by gffread 0.12.9, none on a spike-in contig) and sorted as the pipeline sorts. On that alignment, FLAIR ran its stringent collapse at a support of 3 after its own conversion and correction of the records of mapping quality 1 or more, IsoQuant its fixed line, Bambu a novel discovery rate (NDR) of 0.2 with subset transcripts kept. StringTie2’s authors’ parameters are its fixed line, on the first alignment. Each LRGASP entry’s line (below) takes the same options, with Bambu’s NDR at 0.2 and StringTie2’s fixed line standing for an entry that ran long and short reads together, and every option, as passed, is given with the benchmark (Data availability).

A multi-exon ground-truth transcript is expressed in a run when at least two primary alignments of the run’s unguided genome alignment, the pipeline’s, carry it whole, every intron and no other. Recall is the share of the expressed transcripts whose intron chain a multi-exon model carries on the same strand, and precision the share of the multi-exon models on the design’s contigs whose intron chain is a ground-truth transcript’s, expressed or not. The sequins are scored on chrIS and the SIRVs on SIRV1 to SIRV7, each contig alone and then summed, and gffcompare 0.12.10 agreed with the tally on every scoring that had a multi-exon model. Both families are scored against the same expressed sets. The minimum is Autoref’s own: its models carry 0 of the 27 spike-in transcripts that exactly one read carries whole in a run and 9 of the 9 that exactly two carry, all sequins, so on the sequins recall partly measures that minimum.

FLAIR made no model on any of the 115 spike-in contigs, in either run or family, because FLAIR 2.0.0’s `flair correct` sets aside every read on a contig the annotation does not cover: at the fixed line every record on the scored contigs, and at its authors’ parameters every primary record of mapping quality 1 or more. IsoQuant’s two lines made the same models on these contigs, its model files identical in 16 of 16 run-contigs.

#### The other tools’ own data: the withheld SIRV isoforms and the RT-PCR targets

LRGASP (Pardo-Palacios et al. 2024), to which the authors of StringTie2, FLAIR, IsoQuant and Bambu each entered their tool, published every entry’s results on direct RNA of human WTC11 and mouse embryonic stem (ES) cells with Lexogen’s SIRV spike-ins.

The reads took the pipeline’s lanes, as on the withheld-reference test: LRGASP’s FASTQ files as published (each sample’s three replicates concatenated) and LRGASP’s own references (`lrgasp_grch38_sirvs.fasta` with `lrgasp_gencode_v38_sirvs.gtf`; `lrgasp_grcm39_sirvs.fasta` with `lrgasp_gencode_vM27_sirvs.gtf`), the transcriptome cut from them by gffread. The transcriptome lane (minimap2 2.30) was sorted by T2GD 1.21.3 and then read by INDEGRA 1.3.11, whose three products are Autoref’s inputs. The genome lane is the alignment that Autoref’s genome-space assembly and every assembler’s fixed line read:

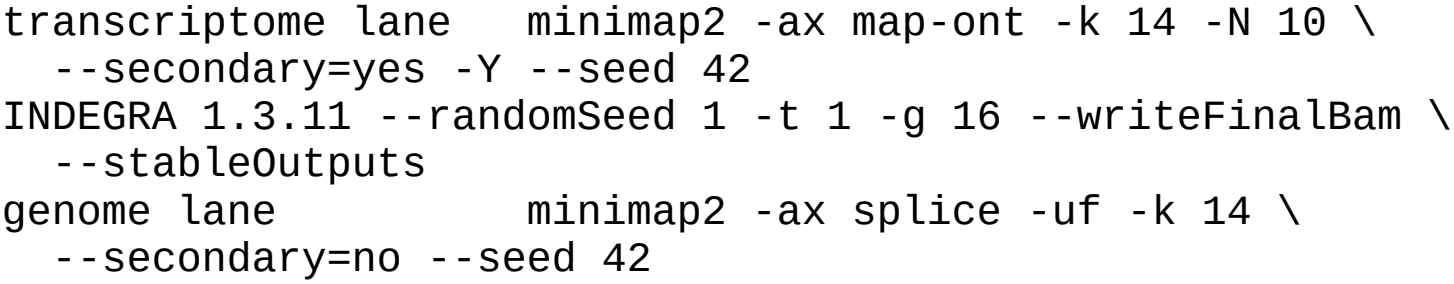

Each entry’s line read a second alignment of the same reads, made by the same command with the guide’s junctions added (`--junc-bed`) and built once per dataset as each tool’s own pipeline or paper builds it: the minimap2 call of `flair align --nvrna --junction_bed`, and the junction-guided alignment of IsoQuant’s and of Bambu’s papers (Prjibelski et al. 2023, Chen et al. 2023). Autoref ran its operating point at its fixed command line, and the run’s record states its calls as calls of the genome-space path (Appendix A).

The fixed line is the benchmark’s (Appendix B). The entry’s line takes the options that the entry’s submitters give in the LRGASP article’s supporting information (Pardo-Palacios et al. 2024), each mapped onto the release that ran here, as given under H1975’s spike-ins. Bambu writes every annotated transcript, expressed or not, so on LRGASP’s data its models were scored with a read count of at least 1, our rule, as IsoQuant’s authors also did (Prjibelski et al. 2023). A model written without a strand was set aside before every scoring of LRGASP’s data and of H1975, under one rule for every line, written after LRGASP’s own evaluation stopped on such a model. The rule set aside some of StringTie2’s models, every one single-exon, and none lay at the SIRV loci or on H1975’s scored contigs.

#### Satellites of a discovery at the SIRV loci and in H1975

To find what lies behind Autoref’s unmatched calls at the SIRV loci, we compared its calls there with Lexogen’s complete annotation on each call’s strand, from the runs’ existing outputs, with nothing run again. They comprise every call of the operating point at the SIRV loci that matched no withheld isoform in the withheld-SIRV test, and every call it wrote there in the runs on LRGASP’s own references unaltered, whose guide contains the complete annotation. An unmatched call is a *satellite* of a withheld isoform that Autoref also called with its exact intron chain when it is a part of that isoform’s chain or carries splice sites 1 to 20 nt from its sites. After H1975’s scores had been seen, Autoref’s unmatched multi-exon models on its spike-in contigs were classed in the same way, against LongBench’s spike-in annotations and with the same script, a spike-in transcript that Autoref called with its exact chain in the same run taking the place of the withheld isoform. The models, matched models and recovered spike-in transcripts it counts on every contig of both runs equal the scoring’s.

#### The assemblers’ tuning and the mouse and *Arabidopsis* collections

Autoref 1.8 and 1.9 were tuned on the two tuning collections alone, and their records count 30 configurations scored there: every configuration of releases 1.8.0 and 1.9.0, 13 of them scored on the rehearsal collection’s tables alone and 17 on both collections. The patches 1.8.1 and 1.8.2, which fixed defects, are not counted. Each assembler had 24 (StringTie2), 21 (FLAIR), 25 (IsoQuant) and 24 (Bambu) configurations scored, its fixed line included, in two stages. The first scored a grid of the tool’s main options, and the second, the one adaptive round, scored variations of the first stage’s best (Autoref’s own configurations included rules designed after earlier scores). FLAIR’s first stage included its default support of 3 and its authors’ parameters.

The criterion, fixed before any score, is the mean, over the earlier tuning collection and the rehearsal collection, of the tool’s F1 under the overlap rule in its pre-specified view (StringTie2 and FLAIR raw, IsoQuant and Bambu in the novel view), from the whole output, by the scorer of record. A tie (means within 0.002) went to the higher mean precision, and then to the configuration with fewer parameters changed from the fixed line. StringTie2’s tuned line was chosen so, tied with its fixed line. The tuned lines were fixed by script from the tables before the mouse and *Arabidopsis* collections were made.

The generator drew two collections of the held-out collection’s design at new seeds on real backgrounds. The mouse collection (GRCm39 with Ensembl release 114; a liver direct RNA run from our laboratory, RNA002 chemistry, published with (Santos-Rodriguez et al. 2026)) is the control, whose transcript structure matches human in most of the quantities on which Autoref’s constants rest. The *Arabidopsis thaliana* collection (TAIR10 with Ensembl Plants release 61; a direct RNA run of Col-0 flower buds from our laboratory, RNA004 chemistry) is the test, whose introns are shorter. Every assembler ran on both at its fixed and at its tuned line, and Autoref’s four outputs ran from their fixed command lines.

*Arabidopsis thaliana* Col-0 plants were grown on soil at the Institut de biologie moléculaire des plantes (Strasbourg) in 16 h light at 21 °C and 8 h darkness at 18 °C, and closed flower buds were harvested from 6-week-old plants, pooled from 8 plants. RNA was extracted with TRI reagent and purified with the RNeasy MinElute Cleanup Kit, as for the same laboratory’s poly(A) work. The run was sequenced in our laboratory on a MinION (SQK-RNA004) and basecalled with Dorado 1.3.1, model rna004_130bps_sup@v5.2.0.

After the *Arabidopsis* collection’s pre-specified scoring, and before any rescoring or the mouse collection’s scoring, we added a second scoring, which takes a call as an echo when its identifier is, as a whole token, an annotated transcript identifier of the collection’s own annotation. On the two tuning collections this rule writes all twenty views identically to the pre-specified rule. The novel views and everything derived from them were scored again under it, and both scorings are reported. The raw views, the gene-level and feature rules and the ceilings are those of the pre-specified scoring.

**Table A1.** The 37 planted classes of the held-out collection, with their counts.

| **Class** | **Code** | **Family** | **What is planted** | **Held-out count** | **Rule of its claim** |
|---|---|---|---|---|---|
| novel isoform | novel_isoform | Autoref’s, real | a splice variant of an annotated gene, single or combinatorial (NIC or NNC) | 240 | overlap |
| splice intermediate | splice_intermediate | Autoref’s, real | a partly spliced molecule: a co-transcriptional ladder, a detained intron, or scattered retention | 100 | overlap |
| pre-mRNA | premrna | Autoref’s, real | the whole span of a multi-exon gene as one exon, every intron retained; drawn at clean integrity | 60 | overlap |
| intergenic transcript | pos | Autoref’s, real | a de novo transcript at an intergenic human locus | 60 | overlap |
| antisense transcript | antisense | Autoref’s, real | a novel transcript on the opposite strand of an annotated gene | 40 | overlap |
| circle, reads not wrapping | circular | Autoref’s, real | a back-spliced chain of an exon subset | 40 | overlap |
| circle, reads wrapping | circular_wrap | Autoref’s, real | a back-spliced run of internal exons, reads wrapping the junction | 40 | overlap |
| fusion, one chromosome | fusion | Autoref’s, real | 5′ exons of one gene joined to 3′ exons of another on the same chromosome at a canonical breakpoint | 40 | overlap |
| fusion, two chromosomes | fusion_trans | Autoref’s, real | the same between chromosomes | 40 | overlap |
| canonical fusion | fus_canonical | MINTIE’s, real | the first two exons of one gene joined to the last two of another | 100 | gene level |
| fusion with an extended exon | fus_ee | MINTIE’s, real | a fusion with an extended exon | 100 | gene level |
| fusion with a novel exon | fus_ne | MINTIE’s, real | a fusion with a novel exon | 100 | gene level |
| fusion with inserted bases | fus_ins | MINTIE’s, real | a fusion with inserted bases at the junction | 100 | gene level |
| gene fused to an intergenic block | fus_unpartnered | MINTIE’s, real | a fusion to an intergenic block | 100 | gene level |
| deletion | tsv_del | MINTIE’s, real | a deletion of 7 to 49 bp in an exon | 100 | feature |
| insertion | tsv_ins | MINTIE’s, real | an insertion of 7 to 49 bp in an exon | 100 | gene level |
| internal tandem duplication | tsv_itd | MINTIE’s, real | an internal tandem duplication | 100 | gene level |
| partial tandem duplication | tsv_ptd | MINTIE’s, real | a partial tandem duplication of 1 to 3 exons | 100 | gene level |
| inversion | tsv_inv | MINTIE’s, real | an inversion of 1 to 3 whole exons | 100 | gene level |
| extended exon | nsv_ee | MINTIE’s, real | an extended exon (30 to 199 bp) | 100 | feature |
| novel exon | nsv_ne | MINTIE’s, real | a novel exon (30 to 199 bp) with canonical flanks | 100 | feature |
| retained intron | nsv_ri | MINTIE’s, real | a retained intron | 100 | feature |
| truncated exons | nsv_te | MINTIE’s, real | truncated exons at one junction (30 to 199 bp) | 100 | feature |
| exon skipping | nsv_us | MINTIE’s, real | an unannotated junction with an exon skipped | 100 | feature |
| chimera, one chromosome | decoy_chimera | Autoref, decoy | a cross-locus join at a non-canonical breakpoint, same chromosome | 40 | overlap |
| chimera, two chromosomes | decoy_chimera_trans | Autoref, decoy | the same between chromosomes | 40 | overlap |
| partial ortholog | decoy_partial_ortholog | Autoref, decoy | a human exon chain with its sequence diverged by about 10 to 20% | 40 | overlap |
| 5′-truncated copy | decoy_degraded | Autoref, decoy | an annotated transcript drawn as 5′-short, 3′-anchored suffixes | 60 | overlap |
| 3′-truncated copy | decoy_degraded_3p | Autoref, decoy | an annotated transcript drawn as 3′-short, 5′-anchored prefixes | 60 | overlap |
| random splice-legal chain | decoy_random | Autoref, decoy | a random splice-legal chain of random bases | 60 | overlap |
| genome region of another species | decoy_species | Autoref, decoy | a window of the mouse genome that does not align to the human one | 60 | overlap |
| splice site wobbled | decoy_nearmiss | Autoref, decoy | an annotated transcript with one splice site moved by 2 to 8 nt | 59 | overlap |
| near-miss deletion | decoy_tsv_del | near-miss, decoy | a deletion of 3 to 6 bp | 40 | gene level |
| near-miss insertion | decoy_tsv_ins | near-miss, decoy | an insertion of 3 to 6 bp | 40 | gene level |
| near-miss tandem duplication | decoy_tsv_itd | near-miss, decoy | a duplication of 3 to 6 bp | 40 | gene level |
| near-miss extended exon | decoy_nsv_ee | near-miss, decoy | an exon extended by 1 to 2 bp | 40 | gene level |
| near-miss truncated exon | decoy_nsv_te | near-miss, decoy | a junction moved by 1 to 2 bp | 40 | gene level |
| wild-type twin | wt_allele | twin | the unmodified base transcript of every planted MINTIE-class variant, at the same depth | 2,100 | not scored |

The rehearsal collection has the same design at other seeds; the earlier tuning collection has the first nine real classes and the first eight decoy classes (1,080 transcripts, of which 660 real). The rule of each class’s claim is the pre-specified one (Appendix D). The first column gives the name this article prints for each class; the second gives its code.

**Table A2.** Tool-level results on the held-out collection.

| **Output** | **View** | **Calls** | **Precision** | **Recall** | **F1** | **Decoy calls** | **Unmatched calls** |
|---|---|---|---|---|---|---|---|
| Autoref 1.9.0, operating point | raw (pre-specified) | 2,508 | 0.736 [0.719, 0.753] (1,847 of 2,508) | 0.394 [0.373, 0.414] (850 of 2,160) | 0.513 | 11 | 650 |
| Autoref 1.9.0, unfiltered set | raw (pre-specified) | 5,862 | 0.438 [0.426, 0.451] (2,569 of 5,862) | 0.591 [0.570, 0.611] (1,276 of 2,160) | 0.503 | 274 | 3,019 |
| Autoref 1.9.0, full discovery set | raw (pre-specified) | 5,853 | 0.444 [0.432, 0.457] (2,600 of 5,853) | 0.593 [0.572, 0.613] (1,280 of 2,160) | 0.508 | 274 | 2,979 |
| StringTie2 2.2.3 | raw (pre-specified) | 4,174 | 0.268 [0.255, 0.281] (1,118 of 4,174) | 0.456 [0.435, 0.477] (985 of 2,160) | 0.337 | 233 | 2,823 |
| FLAIR 2.0.0 | raw (pre-specified) | 3,989 | 0.213 [0.201, 0.226] (851 of 3,989) | 0.325 [0.306, 0.346] (703 of 2,160) | 0.258 | 267 | 2,871 |
| IsoQuant 3.6.2 | novel (pre-specified) | 507 | 0.785 [0.747, 0.819] (398 of 507) | 0.183 [0.167, 0.200] (395 of 2,160) | 0.297 | 8 | 101 |
| Bambu 3.12.1 | novel (pre-specified) | 474 | 0.745 [0.704, 0.782] (353 of 474) | 0.132 [0.118, 0.147] (285 of 2,160) | 0.224 | 0 | 121 |
| Autoref 1.9.0, operating point | novel | 2,508 | 0.736 [0.719, 0.753] (1,847 of 2,508) | 0.394 [0.373, 0.414] (850 of 2,160) | 0.513 | 11 | 650 |
| Autoref 1.9.0, unfiltered set | novel | 5,862 | 0.438 [0.426, 0.451] (2,569 of 5,862) | 0.591 [0.570, 0.611] (1,276 of 2,160) | 0.503 | 274 | 3,019 |
| Autoref 1.9.0, full discovery set | novel | 5,853 | 0.444 [0.432, 0.457] (2,600 of 5,853) | 0.593 [0.572, 0.613] (1,280 of 2,160) | 0.508 | 274 | 2,979 |
| StringTie2 2.2.3 | novel | 4,174 | 0.268 [0.255, 0.281] (1,118 of 4,174) | 0.456 [0.435, 0.477] (985 of 2,160) | 0.337 | 233 | 2,823 |
| FLAIR 2.0.0 | novel | 2,073 | 0.390 [0.369, 0.411] (808 of 2,073) | 0.309 [0.290, 0.329] (668 of 2,160) | 0.345 | 140 | 1,125 |
| IsoQuant 3.6.2 | raw | 2,892 | 0.162 [0.149, 0.176] (468 of 2,892) | 0.214 [0.198, 0.232] (463 of 2,160) | 0.184 | 156 | 2,268 |
| Bambu 3.12.1 | raw | 388,428 | 0.017 [0.016, 0.017] (6,494 of 388,428) | 0.411 [0.391, 0.432] (888 of 2,160) | 0.032 | 4,583 | 377,351 |

Precision: calls credited to a real planted transcript of all calls; recall: real planted transcripts recovered of every real planted transcript; each with its counts and a 95% Wilson interval; F1 from the same counts. The novel view drops the calls that name an annotated transcript; it keeps a model that re-states the annotation under an identifier of the tool’s own, as every StringTie2 model and some FLAIR models carry one (Appendix E). The known-model filter of the one scoring (Appendix D) finds the models that only re-state the annotation by their exons, whatever their identifier. Appendix E bounds each output’s F1 in its pre-specified view with those models removed, after the blind run. The pre-specified views were assigned on the premise that FLAIR writes no echo, a call that names an annotated transcript; on this collection 1,916 of FLAIR’s 3,989 calls were echoes, and in the novel view (second block) FLAIR’s F1, 0.345, is the highest of the four assemblers’.

**Table A3.** The withheld-reference test by sample and tool.

| **Measure** | **Autoref 1.9.0 default run** | **Autoref 1.9.0 operating point** | **StringTie2 2.2.3** | **FLAIR 2.0.0** | **IsoQuant 3.6.2** | **Bambu 3.12.1** |
|---|---|---|---|---|---|---|
| models written | 1,978 / 1,918 / 2,699 / 4,177 | 306 / 290 / 280 / 317 | 4,232 / 3,842 / 4,837 / 5,868 | 7,303 / 7,045 / 9,049 / 18,799 | 2,495 / 2,184 / 2,645 / 2,000 | 252,689 / 252,680 / 252,703 / 252,708 |
| presented as annotated | 0 / 0 / 0 / 0 | 0 / 0 / 0 / 0 | 1,975 / 1,792 / 2,167 / 1,912 | 1,975 / 1,712 / 2,097 / 1,381 | 2,392 / 2,081 / 2,536 / 1,915 | 252,598 / 252,598 / 252,598 / 252,598 |
| novel calls | 1,978 / 1,918 / 2,699 / 4,177 | 306 / 290 / 280 / 317 | 2,257 / 2,050 / 2,670 / 3,956 | 5,328 / 5,333 / 6,952 / 17,418 | 103 / 103 / 109 / 85 | 91 / 82 / 105 / 110 |
| novel spliced | 340 / 274 / 314 / 299 | 233 / 194 / 205 / 207 | 1,833 / 1,636 / 1,957 / 2,895 | 1,864 / 1,726 / 2,074 / 4,651 | 103 / 103 / 109 / 85 | 91 / 82 / 105 / 110 |
| recovered of 200 | 143 / 142 / 146 / 125 | 110 / 115 / 114 / 98 | 146 / 142 / 145 / 145 | 121 / 120 / 123 / 119 | 95 / 93 / 98 / 74 | 55 / 56 / 73 / 65 |
| recovered of 200, its 95% Wilson interval | [0.649, 0.773] / [0.644, 0.768] / [0.665, 0.787] / [0.556, 0.689] | [0.481, 0.617] / [0.506, 0.641] / [0.501, 0.637] / [0.422, 0.559] | [0.665, 0.787] / [0.644, 0.768] / [0.659, 0.782] / [0.659, 0.782] | [0.536, 0.670] / [0.531, 0.665] / [0.546, 0.680] / [0.526, 0.661] | [0.407, 0.544] / [0.397, 0.534] / [0.422, 0.559] / [0.306, 0.439] | [0.218, 0.341] / [0.222, 0.346] / [0.301, 0.434] / [0.264, 0.393] |
| recovered of the 167 whose chain the remaining guide lacks | 136 / 134 / 138 / 120 | 106 / 109 / 107 / 95 | 127 / 124 / 125 / 126 | 100 / 99 / 101 / 99 | 87 / 84 / 86 / 68 | 55 / 56 / 73 / 65 |
| recovered of those, its 95% Wilson interval | [0.749, 0.866] / [0.736, 0.856] / [0.762, 0.876] / [0.646, 0.781] | [0.559, 0.704] / [0.578, 0.721] / [0.566, 0.710] / [0.493, 0.642] | [0.690, 0.819] / [0.671, 0.803] / [0.678, 0.808] / [0.684, 0.814] | [0.523, 0.670] / [0.517, 0.664] / [0.529, 0.676] / [0.517, 0.664] | [0.446, 0.595] / [0.428, 0.578] / [0.440, 0.590] / [0.336, 0.483] | [0.263, 0.404] / [0.268, 0.410] / [0.364, 0.513] / [0.319, 0.465] |
| recovered of the 33 whose chain a sibling keeps | 7 / 8 / 8 / 5 | 4 / 6 / 7 / 3 | 19 / 18 / 20 / 19 | 21 / 21 / 22 / 20 | 8 / 9 / 12 / 6 | 0 / 0 / 0 / 0 |
| novel spliced calls that recover a withheld transcript | 137 / 136 / 137 / 116 | 109 / 113 / 111 / 95 | 144 / 140 / 142 / 142 | 121 / 120 / 123 / 115 | 95 / 93 / 98 / 74 | 55 / 56 / 73 / 65 |
| share of the novel spliced calls that recover a withheld transcript | 0.403 / 0.496 / 0.436 / 0.388 | 0.468 / 0.582 / 0.541 / 0.459 | 0.079 / 0.086 / 0.073 / 0.049 | 0.065 / 0.070 / 0.059 / 0.025 | 0.922 / 0.903 / 0.899 / 0.871 | 0.604 / 0.683 / 0.695 / 0.591 |
| wall s | 253 / 301 / 223 / 152 | the default run’s | 11.4 / 11.6 / 11.7 / 11.5 | 68.0 / 59.3 / 59.2 / 61.4 | 12,421 / 519 / 585 / 1,634 | 190 / 189 / 194 / 199 |
| largest process GiB | 26.7 / 21.8 / 23.3 / 21.8 | the default run’s | 0.6 / 0.6 / 0.6 / 0.6 | 0.6 / 0.6 / 0.6 / 0.6 | 3.1 / 1.7 / 1.7 / 1.7 | 5.1 / 5.1 / 5.2 / 5.1 |

Each cell gives the four samples in the order SM2_LP / SM3_LP / SM1_HP / SM4_HP.

The withheld-reference test on four HEK293T samples, by sample and tool: Autoref 1.9.0 at our DRS pipeline’s default (every call of the run, whatever its verdict) and at its operating point (the calls whose verdict is “pass”), beside the four assemblers on the same genome alignments with the withheld guide. A withheld transcript is recovered by a call on its chromosome and strand with its exact intron chain or, both single-exon, with a reciprocal overlap of at least one half (Section 2.8). A share of the novel spliced calls is the row above it over the novel spliced calls, computed from the counts and rounded once.

The table’s share is of the novel spliced calls; the minimum for precision that the Results give is over all of a sample’s novel calls. A model is presented as annotated when the tool names it after a transcript of the guide (StringTie2 by its reference_id attribute) and is a novel call otherwise; a novel spliced call has two or more exons.

**Table A4.** The withheld SIRV isoforms by output.

| **Cell line** | **Output** | **Models at the SIRV loci** | **Novel models** | **Withheld isoforms recovered** | **Novel models matching a withheld isoform** | **gffcompare agrees** |
|---|---|---|---|---|---|---|
| WTC11 | Autoref 1.9.0, operating point | 132 | 132 | 0.654 [0.462, 0.806] (17 of 26) | 0.129 [0.082, 0.197] (17 of 132) | yes |
| WTC11 | StringTie2 2.2.3, fixed line | 57 | 18 | 0.308 [0.165, 0.500] (8 of 26) | 0.444 [0.246, 0.663] (8 of 18) | yes |
| WTC11 | FLAIR 2.0.0, fixed line | 57 | 28 | 0.192 [0.085, 0.379] (5 of 26) | 0.179 [0.079, 0.356] (5 of 28) | yes |
| WTC11 | IsoQuant 3.6.2, fixed line | 60 | 18 | 0.654 [0.462, 0.806] (17 of 26) | 0.944 [0.742, 0.990] (17 of 18) | yes |
| WTC11 | Bambu 3.12.1, fixed line | 46 | 3 | 0.115 [0.040, 0.290] (3 of 26) | 1.000 [0.439, 1.000] (3 of 3) | yes |
| WTC11 | FLAIR 2.0.0, the entry’s parameters | 46 | 6 | 0.192 [0.085, 0.379] (5 of 26) | 0.833 [0.436, 0.970] (5 of 6) | yes |
| WTC11 | IsoQuant 3.6.2, the entry’s parameters | 60 | 18 | 0.577 [0.389, 0.745] (15 of 26) | 0.833 [0.608, 0.942] (15 of 18) | yes |
| WTC11 | Bambu 3.12.1, the entry’s parameters | 48 | 5 | 0.115 [0.040, 0.290] (3 of 26) | 0.600 [0.231, 0.882] (3 of 5) | yes |
| ES | Autoref 1.9.0, operating point | 182 | 182 | 0.654 [0.462, 0.806] (17 of 26) | 0.093 [0.059, 0.144] (17 of 182) | yes |
| ES | StringTie2 2.2.3, fixed line | 59 | 18 | 0.308 [0.165, 0.500] (8 of 26) | 0.444 [0.246, 0.663] (8 of 18) | yes |
| ES | FLAIR 2.0.0, fixed line | 61 | 31 | 0.192 [0.085, 0.379] (5 of 26) | 0.161 [0.071, 0.326] (5 of 31) | yes |
| ES | IsoQuant 3.6.2, fixed line | 58 | 17 | 0.615 [0.425, 0.776] (16 of 26) | 0.941 [0.730, 0.990] (16 of 17) | yes |
| ES | Bambu 3.12.1, fixed line | 45 | 2 | 0.077 [0.021, 0.241] (2 of 26) | 1.000 [0.342, 1.000] (2 of 2) | yes |
| ES | FLAIR 2.0.0, the entry’s parameters | 46 | 5 | 0.192 [0.085, 0.379] (5 of 26) | 1.000 [0.566, 1.000] (5 of 5) | yes |
| ES | IsoQuant 3.6.2, the entry’s parameters | 59 | 18 | 0.538 [0.355, 0.712] (14 of 26) | 0.778 [0.548, 0.910] (14 of 18) | yes |
| ES | Bambu 3.12.1, the entry’s parameters | 48 | 5 | 0.115 [0.040, 0.290] (3 of 26) | 0.600 [0.231, 0.882] (3 of 5) | yes |

LRGASP’s direct RNA with the 26 SIRV isoforms that Lexogen’s incomplete annotation lacks withheld from the guide, every output re-run on it and scored at the intron-chain level as IsoQuant’s authors scored this design; gffcompare’s own counts agree with the scorer’s where marked.

LRGASP’s targeted RT-PCR of WTC11 isoforms, each target’s published outcome against every model set: a model carries a target when it spans the target’s amplicon with the target’s introns inside it, LRGASP’s own test. F, the fixed line; A, the entry’s parameters; the LRGASP entries’ own model sets below them, by their pipeline numbers; LS and LO, FLAIR’s own submissions from long and short reads together and from long reads only.

**Table A5.** LRGASP’s RT-PCR targets carried by each model set.

| **Model set** | **Novel supported (of 82)** | **NIC** | **NNC** | **GENCODE-novel** | **Annotated supported (of 43)** | **Unsupported (of 27)** |
|---|---|---|---|---|---|---|
| Autoref | 0.341<br>[0.248, 0.449]<br>(28 of 82) | 0.559<br>[0.395, 0.711]<br>(19 of 34) | 0.364<br>[0.197, 0.570]<br>(8 of 22) | 0.038<br>[0.007, 0.189]<br>(1 of 26) | 0.000<br>[0.000, 0.082]<br>(0 of 43) | 0.000<br>[0.000, 0.125]<br>(0 of 27) |
| FLAIR F | 0.305<br>[0.216, 0.411]<br>(25 of 82) | 0.706<br>[0.538, 0.832]<br>(24 of 34) | 0.000<br>[0.000, 0.149]<br>(0 of 22) | 0.038<br>[0.007, 0.189]<br>(1 of 26) | 0.837<br>[0.700, 0.919]<br>(36 of 43) | 0.185<br>[0.082, 0.367]<br>(5 of 27) |
| FLAIR A | 0.195<br>[0.124, 0.294]<br>(16 of 82) | 0.471<br>[0.315, 0.633]<br>(16 of 34) | 0.000<br>[0.000, 0.149]<br>(0 of 22) | 0.000<br>[0.000, 0.129]<br>(0 of 26) | 0.581<br>[0.433, 0.716]<br>(25 of 43) | 0.074<br>[0.021, 0.234]<br>(2 of 27) |
| StringTie2 (F = A) | 0.256<br>[0.174, 0.360]<br>(21 of 82) | 0.441<br>[0.289, 0.605]<br>(15 of 34) | 0.273<br>[0.132, 0.482]<br>(6 of 22) | 0.000<br>[0.000, 0.129]<br>(0 of 26) | 0.837<br>[0.700, 0.919]<br>(36 of 43) | 0.185<br>[0.082, 0.367]<br>(5 of 27) |
| IsoQuant F | 0.122<br>[0.068, 0.210]<br>(10 of 82) | 0.176<br>[0.083, 0.335]<br>(6 of 34) | 0.182<br>[0.073, 0.385]<br>(4 of 22) | 0.000<br>[0.000, 0.129]<br>(0 of 26) | 0.721<br>[0.573, 0.833]<br>(31 of 43) | 0.185<br>[0.082, 0.367]<br>(5 of 27) |
| IsoQuant A | 0.146<br>[0.086, 0.239]<br>(12 of 82) | 0.176<br>[0.083, 0.335]<br>(6 of 34) | 0.273<br>[0.132, 0.482]<br>(6 of 22) | 0.000<br>[0.000, 0.129]<br>(0 of 26) | 0.721<br>[0.573, 0.833]<br>(31 of 43) | 0.185<br>[0.082, 0.367]<br>(5 of 27) |
| Bambu F | 0.110<br>[0.059, 0.196]<br>(9 of 82) | 0.176<br>[0.083, 0.335]<br>(6 of 34) | 0.136<br>[0.047, 0.333]<br>(3 of 22) | 0.000<br>[0.000, 0.129]<br>(0 of 26) | 0.860<br>[0.727, 0.934]<br>(37 of 43) | 0.185<br>[0.082, 0.367]<br>(5 of 27) |
| Bambu A | 0.183<br>[0.114, 0.280]<br>(15 of 82) | 0.265<br>[0.146, 0.431]<br>(9 of 34) | 0.227<br>[0.101, 0.434]<br>(5 of 22) | 0.038<br>[0.007, 0.189]<br>(1 of 26) | 0.837<br>[0.700, 0.919]<br>(36 of 43) | 0.185<br>[0.082, 0.367]<br>(5 of 27) |
| StringTie2’s own (47, its model file) | 0.256<br>[0.174, 0.360]<br>(21 of 82) | 0.353<br>[0.215, 0.521]<br>(12 of 34) | 0.409<br>[0.233, 0.613]<br>(9 of 22) | 0.000<br>[0.000, 0.129]<br>(0 of 26) | 0.465<br>[0.325, 0.611]<br>(20 of 43) | 0.111<br>[0.039, 0.281]<br>(3 of 27) |
| StringTie2’s own (47, presence table) | 0.268<br>[0.184, 0.373]<br>(22 of 82) | 0.382<br>[0.239, 0.550]<br>(13 of 34) | 0.409<br>[0.233, 0.613]<br>(9 of 22) | 0.000<br>[0.000, 0.129]<br>(0 of 26) | 0.488<br>[0.346, 0.632]<br>(21 of 43) | 0.111<br>[0.039, 0.281]<br>(3 of 27) |
| FLAIR’s own LS (12, presence table) | 0.183<br>[0.114, 0.280]<br>(15 of 82) | 0.324<br>[0.191, 0.492]<br>(11 of 34) | 0.182<br>[0.073, 0.385]<br>(4 of 22) | 0.000<br>[0.000, 0.129]<br>(0 of 26) | 0.535<br>[0.389, 0.675]<br>(23 of 43) | 0.037<br>[0.007, 0.183]<br>(1 of 27) |
| FLAIR’s own LO (11, presence table) | 0.085<br>[0.042, 0.166]<br>(7 of 82) | 0.206<br>[0.103, 0.368]<br>(7 of 34) | 0.000<br>[0.000, 0.149]<br>(0 of 22) | 0.000<br>[0.000, 0.129]<br>(0 of 26) | 0.535<br>[0.389, 0.675]<br>(23 of 43) | 0.037<br>[0.007, 0.183]<br>(1 of 27) |
| Bambu’s own (5, presence table) | 0.146<br>[0.086, 0.239]<br>(12 of 82) | 0.235<br>[0.124, 0.400]<br>(8 of 34) | 0.136<br>[0.047, 0.333]<br>(3 of 22) | 0.038<br>[0.007, 0.189]<br>(1 of 26) | 0.837<br>[0.700, 0.919]<br>(36 of 43) | 0.185<br>[0.082, 0.367]<br>(5 of 27) |
| IsoQuant’s own (32, presence table) | 0.122<br>[0.068, 0.210]<br>(10 of 82) | 0.147<br>[0.064, 0.301]<br>(5 of 34) | 0.227<br>[0.101, 0.434]<br>(5 of 22) | 0.000<br>[0.000, 0.129]<br>(0 of 26) | 0.814<br>[0.674, 0.903]<br>(35 of 43) | 0.185<br>[0.082, 0.367]<br>(5 of 27) |

Of the 27 unsupported targets 21 are novel and 6 annotated: Autoref carried none, and every other set carried 1 to 5, all of them annotated. Autoref writes no annotated transcript as a call and carried none of the 43 supported annotated targets, of which every other set carried 20 to 37. LRGASP published an outcome for 168 targets, 159 of them with a published structure; the table gives the supported and the unsupported of those.

**Table A6.** Areas under the ROC and precision-recall curves on the held-out collection.

| **Output** | **Contrast** | **Status** | **Positive calls** | **Negative calls** | **ROC area [95% CI]** | **Precision-recall area [95% CI]** |
|---|---|---|---|---|---|---|
| Bambu 3.12.1 | real against decoy | no negatives | 353 | 0 |  |  |
| Bambu 3.12.1 | real against decoy or unmatched | computed | 353 | 121 | 0.534 [0.472, 0.594] | 0.756 [0.720, 0.798] |
| IsoQuant 3.6.2 | real against decoy | computed | 398 | 8 | 0.424 [0.169, 0.672] | 0.964 [0.943, 0.987] |
| IsoQuant 3.6.2 | real against decoy or unmatched | computed | 398 | 109 | 0.651 [0.584, 0.719] | 0.812 [0.778, 0.855] |
| StringTie2 2.2.3 | real against decoy | computed | 1,118 | 233 | 0.555 [0.510, 0.598] | 0.818 [0.798, 0.841] |
| StringTie2 2.2.3 | real against decoy or unmatched | computed | 1,118 | 3,056 | 0.446 [0.428, 0.465] | 0.225 [0.219, 0.233] |
| FLAIR 2.0.0 | real against decoy | computed | 851 | 267 | 0.445 [0.402, 0.487] | 0.702 [0.683, 0.723] |
| FLAIR 2.0.0 | real against decoy or unmatched | computed | 851 | 3,138 | 0.296 [0.279, 0.313] | 0.148 [0.146, 0.151] |
| Autoref 1.9.0, operating point | real against decoy | computed | 1,847 | 11 | 0.788 [0.621, 0.904] | 0.998 [0.995, 0.999] |
| Autoref 1.9.0, operating point | real against decoy or unmatched | computed | 1,847 | 661 | 0.628 [0.605, 0.651] | 0.827 [0.813, 0.841] |
| Autoref 1.9.0, unfiltered set | real against decoy | computed | 2,569 | 274 | 0.823 [0.806, 0.840] | 0.979 [0.976, 0.982] |
| Autoref 1.9.0, unfiltered set | real against decoy or unmatched | computed | 2,569 | 3,293 | 0.723 [0.708, 0.737] | 0.711 [0.694, 0.729] |
| Autoref 1.9.0, full discovery set | real against decoy | computed | 2,600 | 274 | 0.824 [0.807, 0.841] | 0.980 [0.977, 0.982] |
| Autoref 1.9.0, full discovery set | real against decoy or unmatched | computed | 2,600 | 3,253 | 0.728 [0.714, 0.742] | 0.722 [0.705, 0.738] |

ROC areas and precision-recall areas of each output’s ranking score, with 95% percentile intervals of a stratified bootstrap (10,000 resamples), as pre-specified; an output without a negative call, or without a score, is reported by its status. Each output in its pre-specified view. An area is rounded once from the scorer’s value, which has four decimals; where that value’s fourth decimal is a 5, the area’s own third decimal may be one lower.

## Notes

https://github.com/Arnaroo/Autoref

https://biocodecs.org/tools/autoref

### Competing Interest Statement

The authors have declared no competing interest.

